# GenoRelay: ranking cell-cell signals by within-patient distinctiveness in single-cell data

**DOI:** 10.64898/2026.12.28.777218

**Authors:** Alexander Rahman, Md. Tauhidul Islam

## Abstract

**Introduction:** Several ligand-receptor pairs can appear in every patient in a study. GenoRelay identifies which of these equally common signals stand out within each patient.

**Methods:** GenoRelay, an open-source Python package, converts LIANA+ specificity scores from single-cell RNA data to ranks within each patient. It compares each candidate with up to 20 interactions from that patient matched on expression levels and detection rates. It reports recurrence, patient-level support and the number of close matches. The external validation plans were recorded and hashed before either cohort was scored.

**Results:** In five lung cancer cohorts, 17 interactions between myeloid cells and regulatory T cells appeared in all 34 patients. All 17 tied for first by recurrence. By distinctiveness, CD86-CTLA4 ranked first among 253 candidates and COPA-CD74 tied for 233rd. Expression-matched comparisons supported CD86-CTLA4 in all 34 patients and COPA-CD74 in none. CD86-CTLA4 ranked in the top 5% in 31 of 34 patients and in 35 of 41 additional patients from two independent lung studies. In a separate lung atlas (343 patients), stromal CXCL12 to T-cell CXCR4 outranked APP-CD74 in all 336 patients with both interactions, including 213 with adenocarcinoma. The primary breast cancer analysis covered 99 interactions that raw LIANA+ scores could rank across six studies (104 patients). Mean rank spread across studies was 0.2711 with GenoRelay placement and 0.2816 with raw LIANA+ (difference −0.0105, 95% bootstrap interval −0.0370 to 0.0240). The interval included zero. In a prespecified secondary analysis, CD86-CTLA4 ranked in the top 5% in 85 of 100 patients with this interaction. Matched comparisons supported CD86-CTLA4 in all 100 and APP-CD74 in 0 of 77. In both cancers, GenoRelay rankings varied less across studies than the CellChat and CellPhoneDB summaries computed through LIANA+. Shuffling cell labels in the original lung cohorts reduced the CD86-CTLA4 top 5% count from 31 of 34 to 0 of 8.

**Discussion:** GenoRelay helps researchers choose among equally frequent signals by showing which stand out after expression matching and how many patients support each candidate.

## 1 INTRODUCTION

Ligand-receptor inference from single-cell RNA sequencing has become a standard way to propose which signals between cell types might be worth intervening on. Several frameworks score such routes, among them CellPhoneDB (1), CellChat (2) and NicheNet (3), and LIANA+ consolidates many of them by pooling curated resources and aggregating the rankings of published methods (4, 5). What these frameworks return is a ranked list per sample. Converting a list of per-sample rankings into a short list of candidates requires an additional decision, and that decision is rarely stated.

In practice the decision is usually recurrence: the routes detected in the largest number of patients are carried forward. The appeal is obvious, since a signal present in most patients looks more likely to generalize. The difficulty is that detection depends on expression breadth. A route whose ligand and receptor are both broadly expressed will be detected in nearly every patient regardless of whether it is distinctive there. Recurrence therefore conflates two things: how reproducible a signal is, and how much it stands out from the other signals in the same tissue.

We encountered this concretely. In the discovery panel of this study, 49 lung adenocarcinoma donors, the route detected in the largest number of donors was APP-CD74, detected in 49 of 49, while the route the analysis ultimately proposed, stromal CXCL12 to T-cell CXCR4, was detected in 42 of 49. On recurrence APP-CD74 was the stronger candidate and led every leave-one-cohort-out refit. Ranked instead by how each route placed among the other routes in the same donor, the ordering reversed and did so unanimously. The two quantities disagreed about which candidate to pursue.

That observation motivated a tool rather than another analysis (Figure 1). Three things were needed. First, a within-patient comparison that controls for expression breadth, so that a route is judged against other routes of similar abundance in the same tissue rather than against a global background. Second, honest coverage reporting, because in some patients no fair comparison can be constructed and that should be visible rather than silently counted as a failure. Third, the two quantities reported together and never collapsed into one score, because collapsing them hides exactly the disagreement that matters.

**Figure 1.**
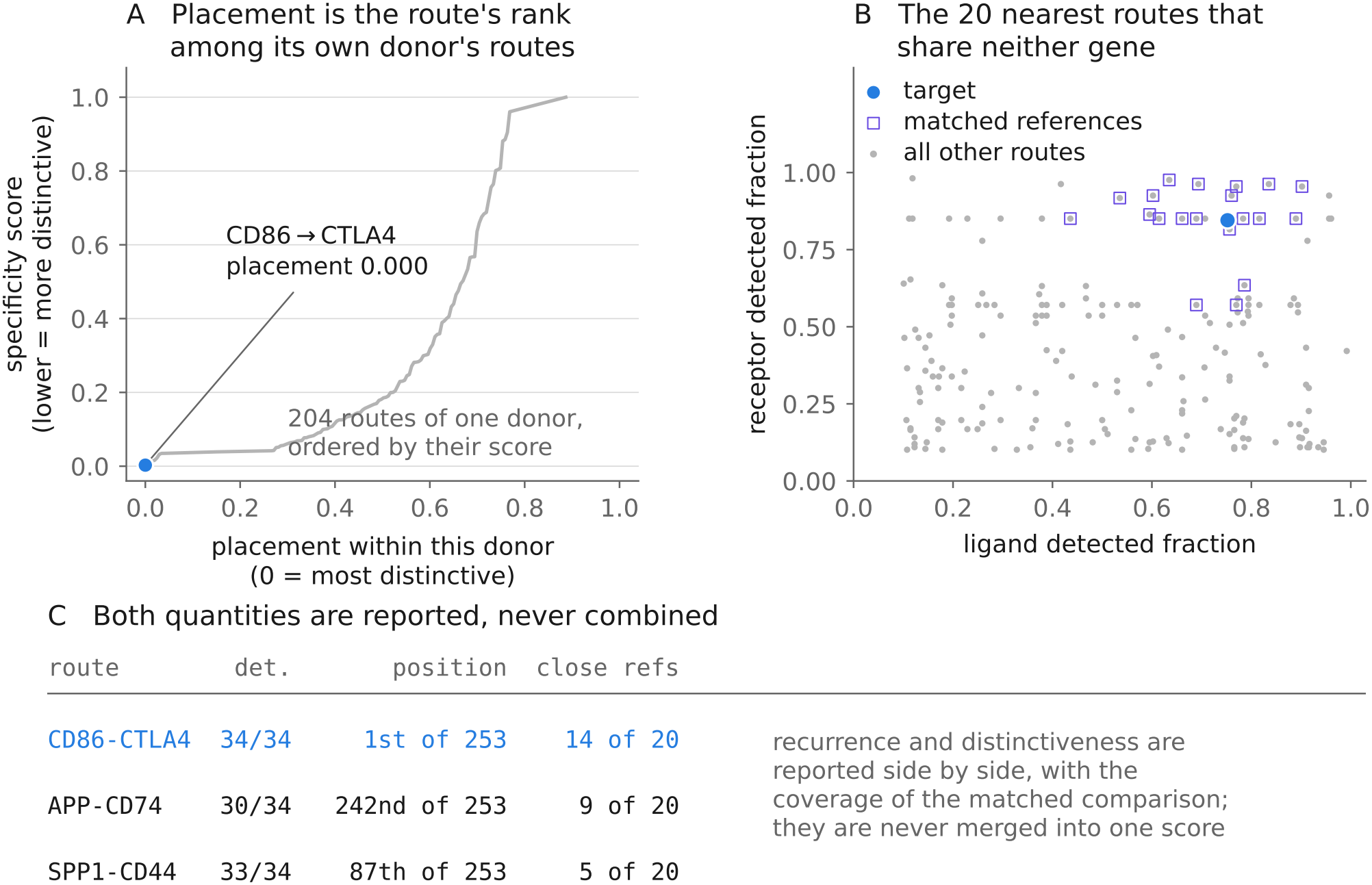
What the tool computes. (A) Placement is a route’s rank among all of the routes scored in the same donor, so 0 is the most distinctive route in that donor and 1 the least; one donor of the regulatory T-cell set is shown. (B) The matched references are the 20 nearest routes in the same donor that share neither gene with the target, nearest on the detected fraction and mean expression of both partners. (C) The decision table reports recurrence and distinctiveness side by side together with the coverage of the matched comparison, and never merges them into one score.

Here we describe GenoRelay, an open implementation of that comparison. We exercise it on four patient sets in lung cancer and then, under two further plans fixed before any score existed, on 41 additional lung patients and on 104 breast cancer patients. We also measure what each step of the method contributes and how its output compares with CellChat and with the CellPhoneDB test on the same donors.

## 2 MATERIALS AND METHODS

### 2.1 Implementation

GenoRelay is a Python package (version 0.3.4, Python >= 3.10) requiring only NumPy and pandas for its ranking functions, with LIANA+ as an optional dependency for producing route tables from single-cell data. It installs with `pip install genorelay`, or from the tagged release with python -m pip install https://github.com/lxfr0/GenoRelay/archive/refs/tags/v0.3.4.zip to pin the exact revision, and provides a library interface and two commands, `genorelay rank` and `genorelay compare`.

#### Input

One row per route per patient, carrying the patient identifier, ligand and receptor identity, the detected fraction and mean expression of each partner, and a specificity score to rank on. Column names written by LIANA+ are accepted directly. Where both a complex column and a bare symbol column are present, the complex is taken as the route’s identity: two different complexes can share a member, and in the atlas used here MIF to CD44_CD74 and MIF to CD74_CXCR4 both reduce to MIF to CD74 if the bare symbol is used.

#### Placement

Within each patient, a route’s placement is (rank − 1)/(n − 1) of its specificity score among that patient’s expression-eligible routes in the chosen direction, with ties averaged. Zero is the most distinctive route in that patient and one the least. A patient whose scores carry no ordering returns a missing value rather than a middle value.

#### Matched references

For each route in each patient, up to 20 other routes from the same patient are selected: they must share neither gene with the target (complex members included), and they are the nearest on the four expression columns after dividing differences by scale factors of 0.20 for detected fractions and 0.75 for mean expressions. Candidate routes from the panel under test are excluded from each other’s reference sets, so two candidates cannot support one another.

#### Matched placement and support

The matched placement is the share of a route’s references that are more distinctive than it, with ties at half credit; zero means it beats all of its references. A patient supports a route when the route is detected there and its matched placement is at most 0.20. A patient in which fewer than five references could be matched is reported as unknown, never as a failure, and two bounds are given: a lower rate treating every unknown as a failure and an upper rate treating every unknown as a success. The matched placement itself is kept for every patient alongside the thresholded verdict. The number of references that are genuinely close, rather than merely nearest, is reported as well, since the 20 nearest routes are taken however far away they are.

Two properties of this definition must be stated. First, the reference pool excludes the other routes of the nominated panel, so that two candidates cannot act as each other’s controls. That is deliberate, but it means a route’s support depends on what was nominated alongside it: SPP1-CD44 reads 9 of 33 donors in the six-route panel used here and 3 of 33 when scored alone. The six-route panel, CD86-CTLA4, CD80-CTLA4, APP-CD74, SPP1-CD44, CD274-PDCD1 and NECTIN2-TIGIT, is used for every support count in the regulatory T-cell direction. The headline routes are unaffected by the choice, CD86-CTLA4 being 34 of 34 and APP-CD74 0 of 30 either way. Second, the chance level of support is not 0.20: with 20 exchangeable references and no ties a route is supported with probability 5 in 21, or 0.238, and ties move that slightly. Measured over every route of this cohort, each scored on its own with no panel exclusion, as in Supplementary Data Sheet 2, the rate is 0.252 under the real labels and 0.249 under shuffled labels (Section 3.10).

#### Testing

The package ships 58 tests which pass on a synthetic 30-patient cohort with a planted answer, a validation script that reproduces, from raw route tables, all thirteen headline numbers of the 343-patient replication reported below, and a second script that regenerates the component analysis of Section 3.11.

#### Availability and requirements

Project link: https://github.com/lxfr0/GenoRelay. Programming language: Python, version 3.10 or newer. Operating system: platform independent, tested on Linux, macOS and Windows. Dependencies: numpy 1.24 or newer and pandas 2.0 or newer for the ranking functions; LIANA+, anndata, scipy and h5py are required only for the optional scoring extra. License: MIT, which places no restriction on non-academic or commercial use. For readers who would rather install nothing, the repository ships a `Dockerfile`; the image installs the package and runs the test suite as it builds, so a successful build is itself a check that the tool works on that machine. A Jupyter notebook, `examples/genorelay_quickstart.ipynb`, runs the whole method on the example cohort one step at a time and is stored with its outputs, so it can be read without being run. The test suite and the image build run on every push through continuous integration. The repository carries machine-readable metadata as `codemeta.json` (CodeMeta 2.0, schema.org SoftwareSourceCode) and `CITATION.cff`, holds the analysis plans, and every release is archived at Zenodo under the concept DOI `10.5281/zenodo.25655056`, which resolves to the most recent version. The version described here is 0.3.4, tagged `v0.3.4` (https://doi.org/10.5281/zenodo.25710843) and installable from the Python Package Index with `pip install genorelay==0.3.4`, which adds the cross-cancer score table and its script and leaves the package itself unchanged from 0.3.3. The analyses of this manuscript were run with versions 0.3.0, 0.3.1 and 0.3.3 (https://doi.org/10.5281/zenodo.25655057, https://doi.org/10.5281/zenodo.25677622 and https://doi.org/10.5281/zenodo.25702055); the ranking functions are the same in every version, and version 0.3.4 reproduces the checks of the validation scripts.

### 2.2 Route tables

Route tables were produced with LIANA+ 2.1.2 `rank_aggregate` applied to each patient separately and never pooled, using the consensus resource of 4,620 ligand-receptor pairs, a detection threshold of 0.10, a minimum of 10 cells per group, 100 cell-label permutations, random seed 1337, and robust rank aggregation (6). Counts were scaled to 10,000 per cell and log(1+x) transformed with Scanpy (7). Duplicate gene symbols were summed before normalization. Routes were extracted in the chosen sender-to-receiver direction after all eligible groups in the patient had been scored. The consensus resource pools 15 human databases; CellPhoneDB (1) is one of them, and the CellPhoneDB permutation test is one of the five scoring methods the aggregation combines, alongside Connectome (8), NATMI (9), SingleCellSignalR (10) and a log fold-change score.

### 2.3 Patient sets

Twelve sets were used, and their relationship matters for interpretation. Sets 1 to 6 carry the prespecified analyses of Sections 3.2 to 3.12. Sets 7 to 10 were added for the cross-cancer comparison of Section 3.13 after the results of Sections 3.3 and 3.8 had been seen. Sets 11 and 12 belong to that section as well and follow a plan whose text, patient list and code were hashed and timestamped before either set was scored.

1. **Discovery panel, 49 donors, 8 cohorts**, stromal to T-cell direction, in which the disagreement between the two quantities was first observed. Its cohort accessions are listed in Data availability, its per-donor tables are archived with the package, and its results are quoted as obtained.
2. **Independent replication, 343 patients** (215 adenocarcinoma, 128 squamous; 288 Berlin, 55 Cologne) from the LuCaS+ lung atlas (11), stromal to T-cell direction. None of these patients is in the discovery panel.
3. **Myeloid to regulatory T-cell direction, 34 donors** across five cohorts (He (12), Lambrechts (13), Laughney (14), Wu (15) and a histologic-subtype atlas deposited at CELLxGENE). **These are not new patients. They come from the same studies as set 1, in a direction never examined there**, because the discovery analysis treated T cells as a single compartment. The novelty is the direction and the pre-specification, not the cohort.
4. **Myeloid to CD8 T-cell direction, 38 donors**, same five cohorts, same caveat.
5. **External lung validation, 41 patients**, myeloid to regulatory T-cell direction, from two studies of the extended lung cancer atlas (16) that contributed nothing to any earlier ranking: Leader and colleagues (17), 29 eligible of 30 patients, and the UKIM-V cohort of the atlas, 12 of 12.
6. **Second tissue, 104 breast cancer patients**, myeloid to regulatory T-cell direction, from six studies of an integrated breast cancer atlas deposited at CELLxGENE (18): the Bassez study with 24 eligible patients, Pal with 23, Wu with 24, Qian with 12, Tietscher with 11 and Wang with 10. Studies with fewer than ten eligible patients were outside the primary analysis.
7. **Head and neck squamous carcinoma, 40 donors** of 44, myeloid to regulatory T-cell direction, from a global HPV-negative atlas of five studies deposited at CELLxGENE, 227,816 cells. Only primary tumor tissue was scored; 32,335 lymph-node cells were set aside before scoring.
8. **Colorectal adenocarcinoma, 61 donors** of 62, same direction, from the atlas of Pelka and colleagues (21), 257,251 tumor cells of 370,115; adjacent normal colon was set aside before scoring.
9. **High-grade serous ovarian carcinoma, 30 donors** in a discovery panel and **16 in four further studies**, with a separate metastatic set of 10, cancer cell to monocyte and macrophage direction.
10. **Pancreatic ductal adenocarcinoma, 58 regions from 17 patients** (24), fibroblast to T-cell direction, in which the unit of analysis is the region rather than the patient.
11. **Colorectal adenocarcinoma, 105 patients in four studies**, myeloid to regulatory T-cell direction, assembled so that the colorectal row of Table 7 rests on more than one study: 56 of the 61 donors of set 8, with 20 from Lee and colleagues (25), 19 from Joanito and colleagues (26) and 10 from Uhlitz and colleagues (27), all drawn from the integrated colorectal atlas deposited at CELLxGENE. Five donors of set 8 were set aside before scoring, two whose material was enrichment-only, one with four regulatory T cells in the unenriched fraction and two without a colon-specific subtype; set 8 is reported unchanged beside this one.
12. **Pancreatic ductal adenocarcinoma, 52 patients in four studies**, fibroblast to T-cell direction, for the same reason: the 17 patients of set 10 (24) pooled across their regions, with 16 from Werba and colleagues (28), 13 from Steele and colleagues (29) and six from Chen and colleagues (30), drawn from the pancreatic atlas hosted at the UCSC Cell Browser. Pooling precedes scoring here, so one further confirmed tumor region joins an existing patient; set 10 is reported unchanged beside this one.

Sets 1 to 10 reuse material examined elsewhere in this paper or in the studies they come from. The 84 patients contributed by the six studies added in sets 11 and 12, that is all of them but the Pelka and Cui Zhou material, appear nowhere else here. Six independent replications are therefore not claimed, and each prespecified endpoint keeps the definition and the population of its own plan.

The cohort used to nominate candidates in the discovery analysis was excluded from sets 3 and 4. Four of the ten available cohorts carry no regulatory T-cell label and were excluded, leaving five. A donor was eligible with at least 10 cells in each of the two compartments. Compartments follow the depositing authors’ cell-type labels; conventional, myeloid and plasmacytoid dendritic cells are assigned to the myeloid compartment in every cohort.

### 2.4 Pre-specification

For the replication in Section 3.2 and the analyses of sets 3 to 6, we specified eligibility, the primary endpoint, the null distribution and the decision rules before ranking routes in each patient set and direction. The repository holds the plans under `plans/` and Section S1 of the Supplementary Material presents them with standardized terminology. SHA-256 digests and timestamps recorded before analysis are `1b67771a421922621d60f38d421506c29f8514979ed5b7300188644881327b33` for set 5 and `996f83325703dda85704d651063a7bd76b5fe3adb352b0e55288ab3c32b7609f` for set 6 (both 2026-12-27T09:08:40Z), and `sha256sum -c` verifies them against the files in the repository. The replication plan was written at 2026-12-26T05:02:50Z, the set 3 plan at 2026-12-26T07:18:56Z and the set 4 plan at 2026-12-26T07:28:40Z. For sets 5 and 6 the analysis code was hashed together with the plans, after being run only on data already analyzed, where it reproduced the archived results. Cell counts used for eligibility were determined before the plans were written and are not outcomes; for sets 5 and 6 only donor, study and cell-type labels had been read. The set 5 patients had been used in this project for unrelated questions about gene programs and never for a ligand-receptor score. These are local analysis records, not public preregistrations. Analyses added after results were seen are labeled post hoc wherever they appear.

### 2.5 Statistics

Paired within-patient comparisons use the exact sign test over patients carrying both routes; patients in which the two routes are tied are counted and left out of the test. The test is two-sided, except in set 5, for which the plan fixed a one-sided test. Intervals for proportions are Wilson score intervals, except for the endpoints of sets 5 and 6, for which the plans fixed exact Clopper-Pearson intervals. The pre-specified endpoint for sets 3 to 5, and the positive control of set 6, is the count of donors in which the named route places in the most distinctive 5 percent of that donor’s routes, tested one-sided against Binomial(n, 0.05), where n is the number of donors detecting the route. Positions among routes are reported with the denominator stated, restricted to routes detected in at least a tenth of eligible donors; the restriction changes the position and is always given. Routes with equal scores share the better position.

Reproducibility of a ranking is measured as a spread. Each route’s score is summarized within each study, or within each group of patients, by its median over the patients detecting it; the routes present in every study are ranked on that summary, ranks are scaled to run from 0 to 1 with ties averaged, and the spread of a route is the difference between its highest and lowest scaled rank. That is the procedure fixed in the external validation plans. The five-cohort comparison of Section 3.8 and the partitions of Section 3.11 were run earlier and differ in two steps. Each cohort or group ranked the whole of its own list of eligible routes, and the range was then taken over the routes present in every cohort or group. Their scaled position is the average rank divided by the number of routes ranked, where the procedure above divides the rank minus one by one less than that number. Within either comparison every statistic is scaled the same way, so neither choice favours one of them. The statistic reported is the mean spread over routes, so smaller is more reproducible. The raw LIANA+ specificity score takes its ceiling value of 1.0 for about a third of a patient’s routes and assigns those no order; routes whose pooled median raw score is below 1.0 are called orderable. Intervals for a difference in mean spread come from 2,000 bootstrap resamples of patients within study, with the same resample used for both scores.

## 3 RESULTS

### 3.1 The two quantities disagree, and the disagreement is systematic

In the 34-donor myeloid to regulatory T-cell set, 253 routes were detected in at least a tenth of donors. Seventeen of them were detected in all 34 donors, so recurrence ranks all seventeen equal first and cannot order them. By within-patient distinctiveness the same seventeen run from 1st to 233rd of 253 (Figure 2): CD86-CTLA4 is 1st, GRN-TNFRSF1B 14th, ICAM1-IL2RA 16th, CD14-ITGB1 34th and CD58-CD2 39th, while the CD44 and integrin adhesion contacts TIMP2-CD44, TIMP2-ITGB1, LGALS1-ITGB1, VIM-CD44, PKM-CD44 and ADAM10-CD44 sit between 105th and 170th, and COPA-CD74 is 233rd. Routes that a count of patients treats as identical occupy almost the whole range of the distinctiveness list.

**Figure 2.**
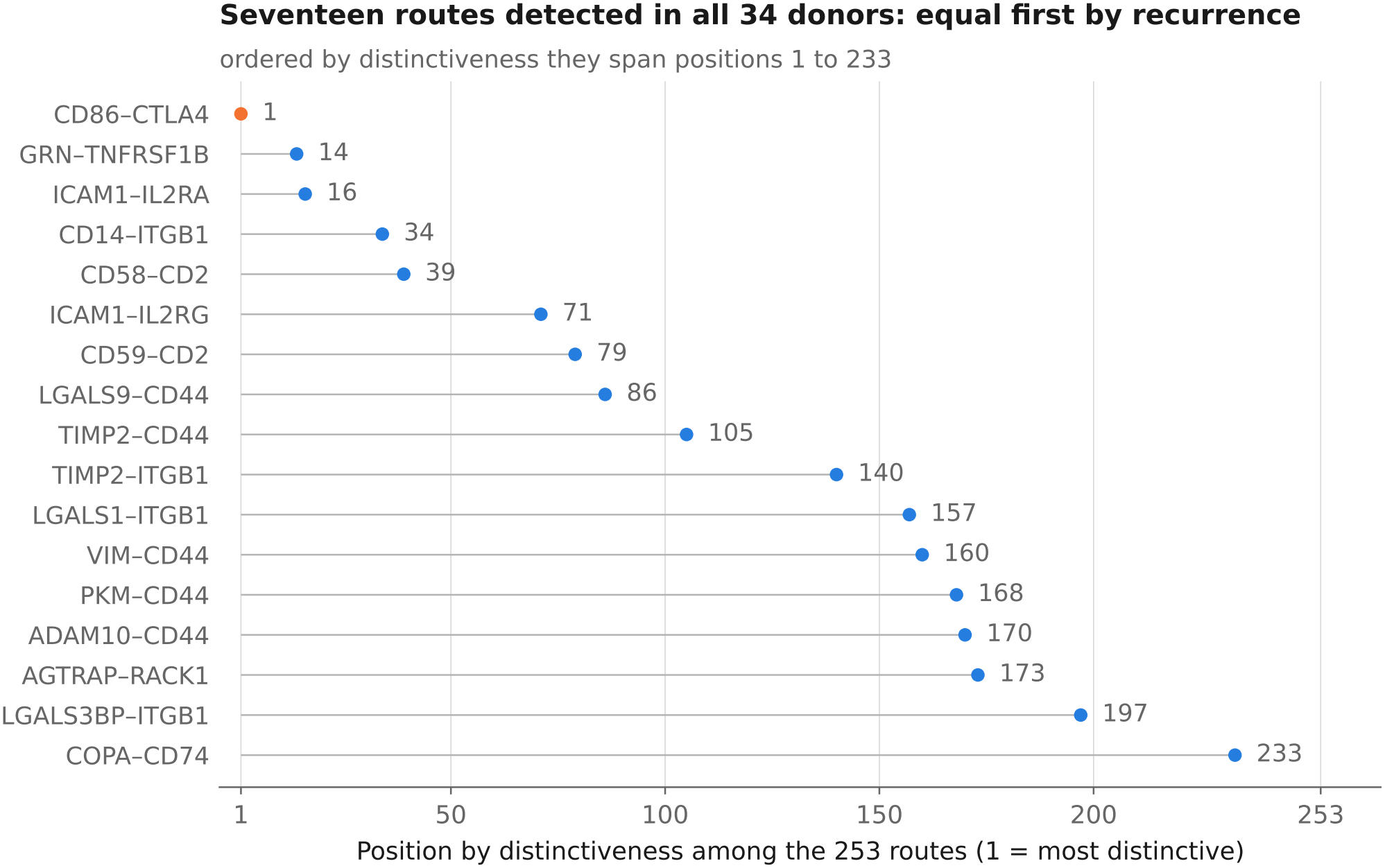
Seventeen routes tie for first on recurrence and span the whole list on distinctiveness. Each row is one of the 17 routes detected in all 34 donors of the myeloid to regulatory T-cell set, which recurrence counting cannot separate. The horizontal position is the route’s position by median within-patient placement among the 253 eligible routes. CD86-CTLA4 is first of 253 and COPA-CD74 is 233rd; the adhesion and CD44 contacts lie between.

The disagreement is not a general inversion. Across 222 routes detected in at least a tenth of the 215 adenocarcinoma patients of set 2, the rank correlation between number of patients detecting a route and its median placement was −0.31, meaning widely detected routes were if anything *more* distinctive on average. What recurrence cannot do is tell a widely detected route that is distinctive from one that is not.

### 3.2 Replication in 343 independent patients

The discovery result was that stromal CXCL12 to T-cell CXCR4 placed above APP-CD74 within every donor that carried both, in 42 of 42 donors at a 10 percent detection threshold. Applied unchanged to 343 patients of an independent atlas, the result held (Table 1, Figure 3). In adenocarcinoma, CXCL12-CXCR4 was more distinctive than APP-CD74 in **213 of 213** patients carrying both (sign test P = 1.5 × 10^−64^), with median placements of 0.055 and 0.864 against 0.064 and 0.823 in the 49 discovery donors. The result held in squamous carcinoma (123 of 123), across all patients (336 of 336), in each hospital separately (Berlin 184 of 184, Cologne 29 of 29 for adenocarcinoma) and at a 5 percent detection threshold (215 of 215).

**Figure 3.**
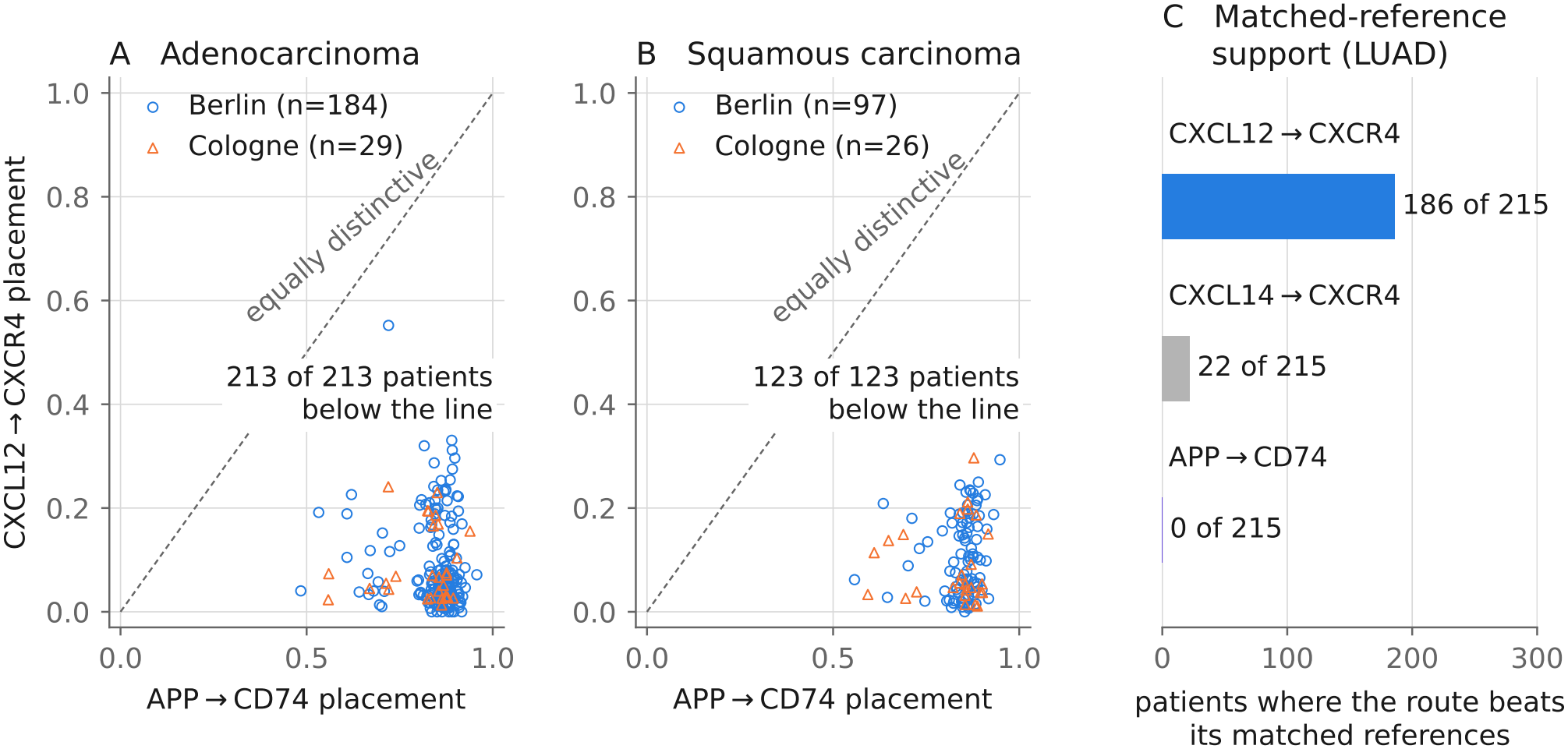
Replication in 343 independent patients. (A, B) Paired within-patient placements of CXCL12-CXCR4 against APP-CD74, one point per patient, by histology and hospital. Every point lies below the diagonal: CXCL12-CXCR4 is the more distinctive route in all 213 adenocarcinoma and all 123 squamous patients carrying both. (C) Matched-reference support among the 215 eligible adenocarcinoma patients, with no unknown patients in any of the three routes.

**Table 1.** Replication of the paired within-patient comparison in 343 independent patients.

| Patient set | n with both | CXCL12-CXCR4 more distinctive | Median placement, CXCL12-CXCR4 | Median placement, APP-CD74 | Sign test P |
|---|---|---|---|---|---|
| Discovery panel | 42 | 42 (100%) | 0.064 | 0.823 | - |
| Adenocarcinoma | 213 | 213 (100%) | 0.055 | 0.864 | 1.5 × 10<sup>−64</sup> |
| Squamous carcinoma | 123 | 123 (100%) | 0.092 | 0.860 | 1.9 × 10<sup>−37</sup> |
| All patients | 336 | 336 (100%) | 0.061 | 0.862 | 1.4 × 10<sup>−101</sup> |
| Adenocarcinoma, Berlin | 184 | 184 (100%) | 0.055 | 0.866 | 8.2 × 10<sup>−56</sup> |
| Adenocarcinoma, Cologne | 29 | 29 (100%) | 0.067 | 0.851 | 3.7 × 10<sup>−9</sup> |

Matched-reference support, adenocarcinoma (n = 215 eligible): CXCL12-CXCR4 186 (86.5%), CXCL14-CXCR4 22 (10.2%), APP-CD74 0 (0%); no unknown patients.

Matched-reference support separated the two routes completely: 186 of 215 adenocarcinoma patients for CXCL12-CXCR4 and **0 of 215** for APP-CD74, with no unknown patients, against 80 percent and 0 of 49 in the discovery donors.

CXCL14-CXCR4, the second candidate of the discovery panel, did not carry over: it was detected in only 38 of 215 patients here against 65 percent in the discovery panel; where detected it was distinctive (37 of 38), but its matched support was 10 percent. Whether this reflects the probe-based, fixed-tissue platform of the replication atlas or the biology is not resolved. The magnitude-oriented scores favoured APP-CD74, in 139 of 213 patients, as they did in the discovery panel; the two score families answer different questions and the divergence was retained rather than collapsed.

### 3.3 A pre-specified endpoint in a direction never examined

The discovery analysis grouped all T cells together. Before ranking myeloid-to-regulatory T-cell routes separately, we recorded and timestamped the prediction that CD86-CTLA4 would rank in the top 5 percent within donors more often than expected by chance. The plan required detection in at least half of eligible donors. We tested the count against a Binomial(n, 0.05) distribution, where n is the number of donors with the route.

The endpoint was met (Table 2, Figure 4A). **CD86-CTLA4 was detected in all 34 donors and placed in the most distinctive 5 percent in 31 of them** (P = 2.4 × 10^−37^), with a median placement of 0.000. It met the endpoint in all five cohorts separately (4 of 5, 18 of 18, 2 of 3, 3 of 4, 4 of 4). It ranked first of 253 routes on distinctiveness, with matched-reference support in **34 of 34** donors. CD80-CTLA4, the secondary endpoint, was detected in 19 donors, placed in the top 5 percent in 11 (P = 2.5 × 10^−10^), ranked third equal of 253, and had support in 19 of 19. APP-CD74 ranked 242nd of 253 with support in **0 of 30**. The placement in each donor is given in Supplementary Table 1 and Supplementary Data Sheet 1, and all 253 routes are listed in Supplementary Data Sheet 2.

**Figure 4.**
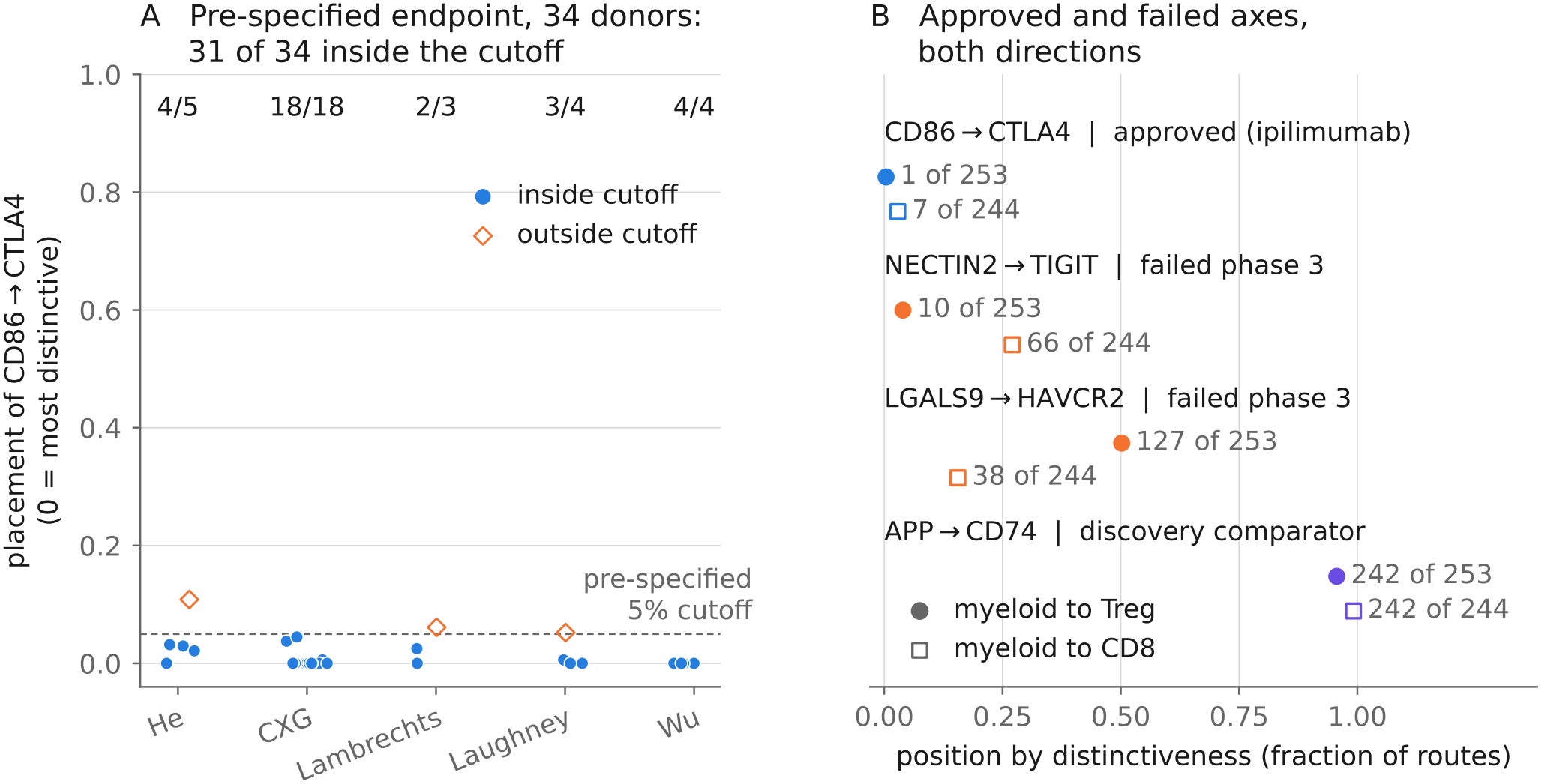
Pre-specified endpoint and the scope of the measure. (A) Placement of CD86-CTLA4 in each of the 34 donors, grouped by cohort, against the 5 percent cutoff fixed in the plan before any ranking existed in this direction; the endpoint is met in all five cohorts separately. (B) Position by distinctiveness of four axes in both directions. NECTIN2-TIGIT is 10th of 253 in the regulatory T-cell direction although its agent did not improve survival in lung cancer, so the measure describes distinctiveness within a patient and is not a predictor of clinical outcome.

**Table 2.**
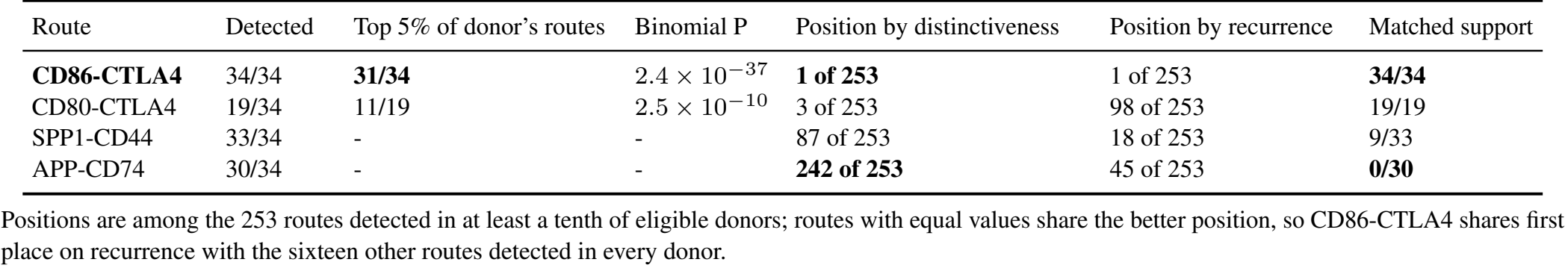
Pre-specified endpoint, myeloid to regulatory T-cell direction (34 donors, 5 cohorts).

| Route | Detected | Top 5% of donor’s routes | Binomial P | Position by distinctiveness | Position by recurrence | Matched support |
|---|---|---|---|---|---|---|
| **CD86-CTLA4** | 34/34 | **31/34** | 2.4 × 10<sup>−37</sup> | **1 of 253** | 1 of 253 | **34/34** |
| CD80-CTLA4 | 19/34 | 11/19 | 2.5 × 10<sup>−10</sup> | 3 of 253 | 98 of 253 | 19/19 |
| SPP1-CD44 | 33/34 | - | - | 87 of 253 | 18 of 253 | 9/33 |
| APP-CD74 | 30/34 | - | - | **242 of 253** | 45 of 253 | **0/30** |

Positions are among the 253 routes detected in at least a tenth of eligible donors; routes with equal values share the better position, so CD86-CTLA4 shares first place on recurrence with the sixteen other routes detected in every donor.

Blockade of CTLA-4 is approved in non-small-cell lung cancer (ipilimumab with nivolumab, 2020). The tool had no access to drug annotation or patient outcome.

Three checks fixed in the plan were applied before any claim. On curation, CD86-CTLA4 is listed in 7 of the 15 human resources pooled by the consensus set and CD80-CTLA4 in 6, so neither is an obscure entry. On detection, CTLA4 was detected in a median 53 percent of each donor’s regulatory T cells and CD86 in 62 percent of myeloid cells, so the result is not an artefact of sparse detection; APP-CD74, for comparison, had partner detection of 81 and 32 percent. On ties, CD86-CTLA4 was the single most distinctive route in 23 of 34 donors and shared first place in a further 8.

One route placed second on distinctiveness and is deliberately not reported as a finding: SPP1-CCR8 is listed in 1 of the 15 human resources, and two literature searches found no study establishing osteopontin as a CCR8 ligand. The same curation rule is applied in the next section to a result that would have been more attractive.

### 3.4 The CD8 direction and the scope of the measure

The second plan designated myeloid PD-L1 to CD8 T-cell PD-1 as the primary route. The plan required detection in at least 19 of 38 donors. At the 10 percent expression threshold, we detected PD-L1 to PD-1 in 2 of 38 donors (median placement 0.419) and PD-L2 to PD-1 in 2 of 38. Both fell below the detection threshold for evaluating replication (Supplementary Table 2).

Nine of the twelve most distinctive routes in that direction were major histocompatibility complex (MHC) class II to LAG-3 pairs, carried by 30 of 38 donors with a median best placement of 0.050. LAG-3 is the most recently approved checkpoint class and its lung phase 3 program is ongoing, so this is an attractive result. It is not reported as a finding, because HLA-DRA-LAG3 and HLA-DPB1-LAG3 are each listed in 1 of the 15 human resources, failing the same curation rule that excluded SPP1-CCR8. It is recorded here only as an observation about what the ranking returns.

CD86-CTLA4 placed 7th of 244 in this direction, against 143rd by recurrence, with support in 10 of its 12 detecting donors, so the CTLA-4 result is not confined to regulatory T cells.

The pre-declared comparison with failed targets fixes the scope of the measure (Table 3, Figure 4B). NECTIN2-TIGIT and LGALS9-HAVCR2 (TIM-3), whose corresponding agents failed phase 3 trials in lung cancer (SKYSCRAPER-01 and COSTAR Lung), placed 66th and 38th of 244 in the CD8 direction and reached the top 5 percent in no donor. The TIGIT result is published (19); the TIM-3 result was reported in the sponsor’s results announcement (20). In the regulatory T-cell direction NECTIN2-TIGIT placed 10th of 253 with matched support in 27 of its 29 detecting donors. Within-patient distinctiveness is therefore a property of the signal and not a predictor of clinical success, and the tool is to be read as measuring the first.

**Table 3.**
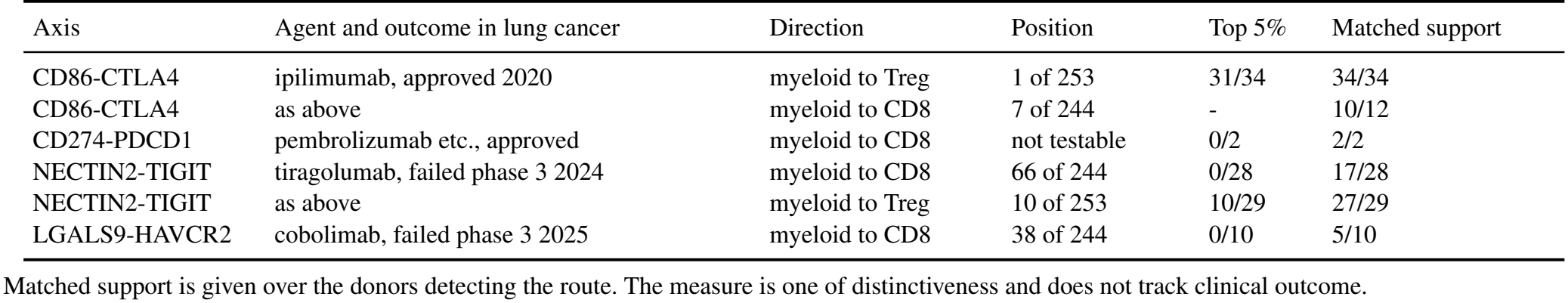
Approved and failed axes across the two directions.

### 3.5 Robustness to the scoring method and the database

The aggregated specificity score combines the specificity scores of four of the five methods; SingleCellSignalR contributes a magnitude score only. In the 343-patient replication, the CXCL12-CXCR4 over APP-CD74 ordering held under each of the four separately in the 213 adenocarcinoma patients carrying both routes, of 215 (Supplementary Table 11): Connectome, NATMI and log2FC each gave 213 of 213, and the CellPhoneDB permutation test gave 173 wins, 0 losses and 40 exact ties. The ties arise because that test’s p-value floors at zero, where 70 percent of all routes sit; the median patient has 126 routes and only 19 distinct p-values. The same structure appeared in the 49 discovery donors, where that component gave 33 wins, 0 losses and 9 ties.

On database dependence, CXCL12-CXCR4 is listed in all 15 human resources, so the lead result is not an artefact of which database was chosen. CXCL14-CXCR4, the candidate that did not replicate, is listed in 4 of 15.

### 3.6 Examples of use

The whole workflow is two commands. The package ships a synthetic 30-patient cohort with a planted answer, so the output below can be reproduced from a clean install, from the Docker image, or cell by cell in the quickstart notebook, with no data of the user’s own.

A paired comparison of two nominated routes:

~~~
$ genorelay compare --routes examples/example_routes.csv \
         --pair-a CXCL12_CXCR4 --pair-b APP_CD74
{
   “patients_with_both”: 30,
   “patients_a_more_distinctive”: 30,
   “patients_b_more_distinctive”: 0,
   “patients_tied”: 0,
   “fraction”: 1.0,
   “wilson_low”: 0.886, “wilson_high”: 1.0,
   “sign_test_p”: 1.86e-09, “median_placement_a”: 0.000,
   “median_placement_b”: 0.878
}
~~~

And the decision table for a panel:

~~~
$ genorelay rank --routes examples/example_routes.csv \
         --panel CXCL12_CXCR4,APP_CD74 --out out/
~~~

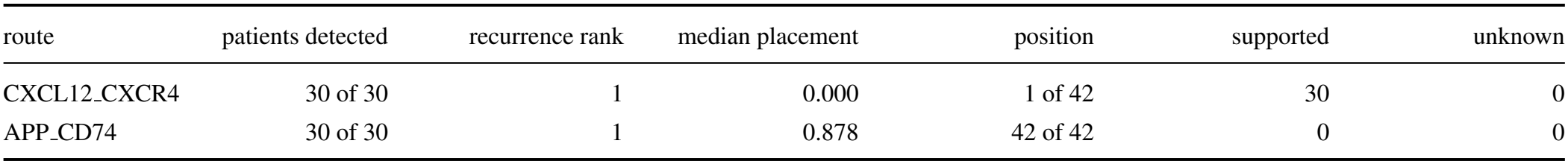

Both routes are detected in every patient, so recurrence cannot separate them and ranks them equal first. By median placement one is the first of the 42 routes and the other the last. That disagreement is the output, not a defect in it. The command also writes `settings.json` recording every parameter used, so a table can be traced back to the run that produced it.

The analyses in this manuscript used the same two commands on real route tables. From Python the equivalent is four calls:

~~~
import genorelay as gr
routes =  gr.add_placement(gr.load_routes(“routes.csv.gz”))
table  =  gr.decision_table(routes, panel=[“CD86_CTLA4”, “APP_CD74”])
pair   =  gr.compare_pairs(routes, “CXCL12_CXCR4”, “APP_CD74”)
~~~

Building the route table from single-cell data, rather than ranking one that already exists, is the optional `score` extra, which wraps LIANA+ one patient at a time.

#### Limitations of the tool as used

It takes a route table as given: a route absent from the input because it failed the detection rule is absent from the ranking, which is why the PD-1 endpoint of Section 3.4 could not be tested. It ranks within one sender-to-receiver direction at a time. And it requires enough routes per patient for a rank to mean anything; patients whose scores carry no ordering return a missing value rather than a middle one.

### 3.7 Comparison with existing tools

Sections 3.1 to 3.3 compare the measure with a convention, recurrence counting. To compare it with tools, we ran the CellChat method (2) as implemented in LIANA+ on the same 34 donors. The cohort runner was changed in one line, so the donors, the resource, the detection rule, the permutation count and the seed are identical; it returned the same 4,713 route rows. These scores are LIANA+’s implementation of the published method and need not match the original R package exactly; the comparison is therefore between methods on one common input. CellChat reports a communication probability and a permutation p-value, and we summarized it over the cohort in the two usual ways: the number of donors in which a route is significant at P <= 0.05, and the mean communication probability (Figure 5 and Supplementary Table 12; all 253 routes in Supplementary Data Sheet 3).

**Figure 5.**
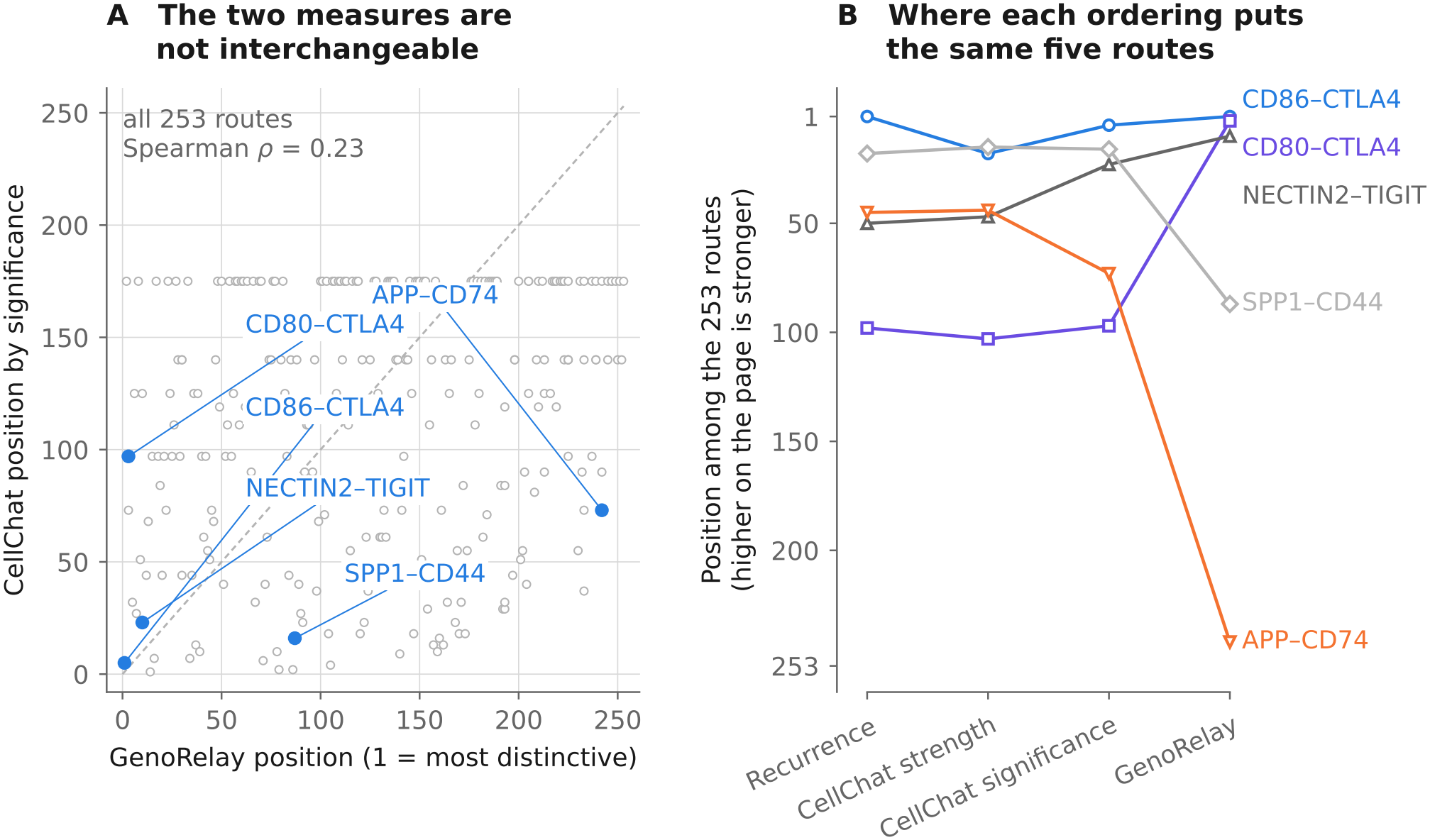
GenoRelay against CellChat on the same 34 donors. (A) Position of each of the 253 regulatory T-cell-direction routes under GenoRelay and under CellChat summarized by significant-donor count. Position 1 is the strongest candidate on each axis and the dashed line is exact agreement. The five routes named in the text are filled and labeled. The two orderings agree only weakly, Spearman rho = 0.23, so neither is a restatement of the other. (B) The same five routes under four orderings: recurrence counting, CellChat by mean communication probability, CellChat by significant-donor count and GenoRelay. Higher on the page is a stronger candidate. CD86-CTLA4 is near the top of all four. APP-CD74 falls from 45th under recurrence to 242nd under GenoRelay, while CD80-CTLA4 moves the opposite way, from 97th under CellChat significance to third equal.

CellChat’s significance count also places CD86-CTLA4 near the top, fifth of 253, and APP-CD74 lower, 73rd. A permutation-based specificity test does considerably better than counting detections, and what fails on these routes is recurrence counting specifically, which puts APP-CD74 45th and ties seventeen routes for first place.

Three differences distinguish the two outputs. First, the two CellChat summaries lead to different shortlists: ranked by communication probability rather than by significance, CellChat returns the broadly expressed set at the top, HLA-B-CD3D, LGALS1-PTPRC, HMGB1-CXCR4, VIM-CD44 and the MIF complexes, with CD86-CTLA4 18th. Across all 253 routes the two summaries agree closely, Spearman rho = 0.88, so the choice of summary does not reorder the list as a whole; it moves the leading positions, which are the ones a user acts on. Second, a position in a cohort list is not a per-patient verdict: CellChat puts APP-CD74 at 73 of 253, while GenoRelay reports support in 0 of 30 donors with a median of 9 close references, a statement a reader can check donor by donor. Third, the orderings carry different information. CD80-CTLA4 is third equal for GenoRelay and 97th for CellChat, because it is detected in only 19 donors and carries a small communication probability; distinctive where detected and strong across a cohort are different quantities. Over all 253 routes the two orderings agree only weakly, Spearman rho = 0.23 (P < 0.001), and GenoRelay and recurrence counting do not agree at all, rho = 0.06 (P = 0.32) (Figure 5A).

The CellPhoneDB permutation test (1) is one of the scores LIANA+ returns for every route, so it can be read from the same run. It is significant at 0.05 for a median 77 percent of a donor’s routes and returns exactly zero for 74 percent, so it screens routes but does not order them: CD86-CTLA4 is significant in 34 of 34 donors, and so are 101 other routes in every donor that detects them. It agrees with the matched comparison on APP-CD74, which it calls significant in 1 of 30 donors. NicheNet (3) addresses a different question, which ligands best explain a gene-expression response in the receiving cells, and is not a like-for-like comparator for a route ranking.

None of this ranks one engine above another: both results come from LIANA+, CellChat through its implementation of that method and the measure reported here through the rank aggregate of specificity scores computed with the same input data, the same interaction resource and the same analysis parameters, so what differs is what is done with a common input. The measure complements a communication method rather than replacing it: a permutation test asks whether a signal is present above chance in the data, while the measure asks, once a signal is present, how far it stands out among that patient’s own routes and how well the comparison behind that statement is supported. The two objectives and their outputs are set side by side in Supplementary Table 8.

### 3.8 Consistency between cohorts

A ranking is only useful if it gives the same answer in the next cohort. We measured that directly. Each of the five cohorts was ranked on its own, each route’s position expressed as a quantile of that cohort’s route list so that cohorts of different size are comparable, and the range between the highest and lowest quantile taken across cohorts. A small range means the route lands in the same place wherever you look. CellChat was summarized both ways, by significant-donor count and by mean communication probability, so that it is not handicapped by our choice.

Across the 81 routes detected in all five cohorts, the mean range is 0.307 for GenoRelay against 0.419 for CellChat by significance, 0.378 for CellChat by strength, 0.343 for the share of donors significant under the CellPhoneDB test and 0.407 for recurrence counting (Figure 6A, Table 4; the range of each route is in Supplementary Data Sheet 4). GenoRelay is the most consistent of the three for 50 of the 81 routes when compared with the two CellChat summaries. A Wilcoxon signed-rank test over the paired ranges gives P = 2.0 × 10^−5^ against the CellChat significance summary, P = 5.6 × 10^−3^ against the strength summary and P = 4.6 × 10^−4^ against recurrence. CD86-CTLA4 sits in the top 0.5 to 2.3 percent of routes in every cohort under our measure, and between the top 2.5 and 28.8 percent under CellChat’s.

**Figure 6.**
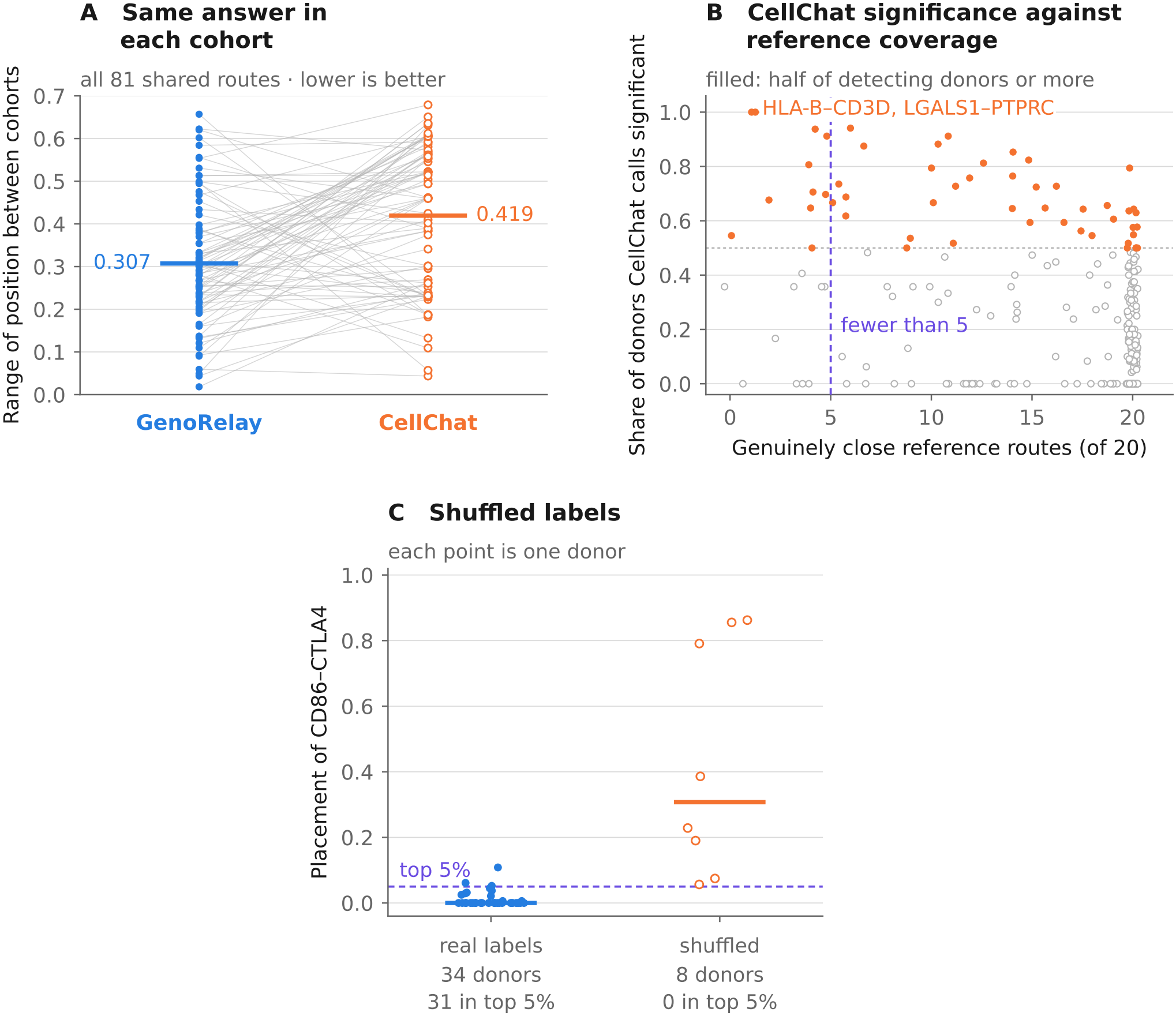
Three properties of the measure. (A) Consistency between cohorts. Each of the 81 routes detected in all five cohorts is ranked within each cohort alone; the value plotted is the range between its highest and lowest quantile position across cohorts, so lower means the route lands in the same place in every cohort. Filled points are GenoRelay, open points CellChat summarized by significant-donor count, and the thick bars are the means, 0.307 against 0.419; Wilcoxon signed-rank P = 2.0 × 10^−5^. (B) Reference coverage against CellChat significance frequency, one point per route. Filled points are routes CellChat calls significant in at least half of its detecting donors. Nine of those 53 routes have fewer than five close references, and the two routes significant in all of their detecting donors at the highest count, 16 of 16, have one. (C) Shuffled labels. Placement of CD86-CTLA4 in each donor under the real compartment labels and after permuting those labels within each donor; bars are medians. The route goes from detected in 34 donors with 31 in the most distinctive 5 percent, to detected in 8 with none.

**Table 4.** Consistency between the five lung cohorts, and reference coverage.

| Route | GenoRelay | CellChat, significance | CellChat, strength | CellPhoneDB test | Close references |
|---|---|---|---|---|---|
| CD86-CTLA4 | 0.018 | 0.262 | 0.237 | 0.194 | 14 of 20 |
| CD80-CTLA4 (three cohorts) | 0.195 | 0.338 | 0.342 | 0.163 | 13 of 20 |
| NECTIN2-TIGIT | 0.197 | 0.605 | 0.511 | 0.194 | 14 of 20 |
| SPP1-CD44 | 0.385 | 0.232 | 0.144 | 0.303 | 5 of 20 |
| APP-CD74 | 0.268 | 0.522 | 0.547 | 0.097 | 9 of 20 |
| **All 81 routes in all five cohorts, mean** | **0.307** | **0.419** | **0.378** | **0.343** |  |

Each route is ranked within each cohort alone and its position expressed as a quantile of that cohort’s route list; the figure given is the range between the highest and lowest quantile across cohorts, so smaller is more consistent. Close references is the median, of 20, that are close on every matching column, in the six-route panel of Section 2.1. Wilcoxon signed-rank over the 81 paired ranges: P = 2.0 × 10<sup>−5</sup> against the CellChat significance summary and P = 5.6 × 10<sup>−3</sup> against the strength summary. The LIANA+ aggregate score from which placement is computed has a mean range of 0.299 on the same routes, and recurrence counting 0.407.

This consistency belongs to the within-patient specificity scale as a whole: the LIANA+ aggregate score from which placement is computed has a mean range of 0.299 on the same routes. What placement and the matched references each add to that score is measured separately in Section 3.11, and the comparison is repeated in a second tissue in Section 3.12. These analyses were added after the results of Section 3.3 were seen and are post hoc.

### 3.9 Coverage of the expression-matched references

The matched comparison only means something when genuinely comparable routes exist in that patient. The package reports how many of the 20 nearest references are close on every matching column, and across the 253 routes the median is 20 of 20, so for most routes the comparison is well supported. Nineteen routes, 8 percent, have a median below 5.

Those routes are not randomly distributed. CellChat is significant in at least half of its detecting donors for 53 of the 253 routes, and 9 of those 53, 17 percent, have fewer than five close references; put the other way, 9 of the 19 routes with fewer than five close references are significant in at least half of their detecting donors, against 44 of the other 234 (Figure 6B). HLA-B-CD3D and LGALS1-PTPRC were significant in all 16 donors in which they were detected, and both have a median of one close reference out of twenty. These are the broadly expressed contacts for which almost nothing in the patient is comparable; the permutation test does not assess whether comparable interactions are available. We report that count for every route (Supplementary Data Sheet 2).

The count also allows a stricter reading of the headline comparison. Of the 30 donors that carry both CD86-CTLA4 and APP-CD74, 21 have at least five close references for both routes; in those 21, CD86-CTLA4 is supported in 21 of 21 and APP-CD74 in 0 of 21. The unknown category, which withholds a verdict when fewer than five references can be matched at all, was not needed in this cohort.

### 3.10 Calibration under shuffled labels

A measure of within-patient distinctiveness must lose its answer when the labels that define the two compartments are destroyed. This check was added after the endpoints of Sections 3.3 and 3.4 had been analyzed, under a plan of its own, written and hashed before the labels were shuffled (`f71d73938fff0347083389bbf6c965f215b4785117f4da13fe57ab162da596e7`, 2026-12-26T10:46:46Z), then permuted the compartment label across the cells of each donor, preserving every group size exactly, and reran the pipeline unchanged.

The primary endpoint behaves as it must. CD86-CTLA4 falls from detected in 34 of 34 donors and in the most distinctive 5 percent in 31 of them, to detected in 8 donors and in the top 5 percent in none; its median placement moves from 0.000 to 0.307 (Figure 6C).

The shuffled run also makes the point of the paper concrete. Mixing the compartments raises the median number of routes per donor from 128 to 240, because both groups then express everything and far more pairs clear the detection rule. A ranking built on how many patients detect a route sees *more* signal after the biology has been destroyed.

The secondary endpoint was met as well. The pooled matched-support rate over all eligible routes was 0.249 under shuffled labels, inside the band of 0.15 to 0.25 fixed in the plan, against 0.252 under the real labels. The two are nearly equal, as expected when a rank among 20 references is pooled over every route; only a named route’s rate carries information. This sets the reference level for every support count in this manuscript. **The pooled level of support in this cohort is 0.25**, 1,103 of 4,374 decided route-donor pairs under the real labels and 2,433 of 9,771 under shuffled labels, each route scored on its own; with 20 exchangeable references and no ties the expected share is 5 in 21, or 0.238. Read against that level, the zeros for APP-CD74, 0 of 215, 0 of 30 and 0 of 32, are stronger than they appear.

### 3.11 What each step contributes

GenoRelay starts from a score that LIANA+ already provides, so the relevant question is what its own steps add to that score. The 343 patients of the replication atlas were divided at random into five groups, 200 times; within each group every statistic was summarized per route, and the spread of each route’s position across the five groups was recorded as defined in Section 2.5. A smaller spread means that a different sample of patients would have returned the same ranking (Table 5; the complete table is Supplementary Table 3). This analysis is post hoc.

**Table 5.** What each step contributes: reproducibility across random groups of the 343 patients.

| Comparison | Statistic | Spread, 10% floor | Spread, 25% floor | Top-ten overlap, 10% | Top-ten overlap, 25% |
|---|---|---|---|---|---|
| Placement, on the routes the raw score orders (151 and 117 routes) | Raw LIANA+ specificity score | 0.127 | 0.110 | 78.8% | 90.5% |
|  | **Placement within the patient** | **0.113** | **0.092** | **82.7%** | **95.6%** |
| Expression matching, on all eligible routes (217 and 155 routes) | Random references | 0.116 | 0.092 |  |  |
|  | **Expression-matched references** | **0.111** | **0.084** |  |  |

Mean spread of a route’s position across five random groups of patients, averaged over 200 partitions; smaller is more reproducible. Top-ten overlap is the mean pairwise overlap of the ten leading routes between groups. The matched statistic had the smaller spread in 91 percent of partitions at the 10 percent floor and in 96 percent at the 25 percent floor. The complete table, including the routes at the raw score’s ceiling, is Supplementary Table 3.

#### Placement

The raw specificity score sits at its ceiling for 66 of the 217 routes detected in at least a tenth of patients, and gives those routes no order. On the 151 routes it does order, placement within the patient was the more reproducible statistic, with a mean spread of 0.113 against 0.127 for the raw score. Over all 217 routes the raw score has the smaller figure, 0.081 against 0.096, because the tied routes share one averaged rank in every group (Supplementary Table 3), so the comparison is made where the raw score gives an order. The ten leading routes were also more stable: the mean overlap of the top ten between groups was 82.7 percent under placement and 78.8 percent under the raw score. With routes restricted to those detected in at least a quarter of patients the difference was larger, 0.092 against 0.110 for spread and 95.6 against 90.5 percent for the top ten. Placement and the cohort median of the raw score are closely related, Spearman rho = 0.98, as they must be; the gain comes from expressing each patient’s scores on that patient’s own scale before they are combined.

#### Expression matching

The matched comparison answers a different question from the ranking, namely whether a route stands out among routes of similar abundance in the same patient, so it is compared with its own control: the same statistic computed with 20 references drawn at random from the same gene-disjoint candidates instead of the 20 nearest in expression. The matched statistic was the more reproducible, with a spread of 0.111 against 0.116, and it was the lower of the two in 91 percent of the 200 partitions. At a quarter-of-patients floor the figures were 0.084 against 0.092 and 96 percent. Matching on expression therefore carries information that an arbitrary reference set does not.

#### Eligibility floor

Every statistic except the recurrence count was more reproducible at the 25 percent floor than at 10 percent. The 10 percent floor is kept as the primary setting throughout because it was the one fixed in the plans, and because the higher floor removes 62 of the 217 routes; the 25 percent figures are given as a sensitivity analysis.

### 3.12 External validation in new lung patients and in a second tissue

Two plans were fixed and hashed, together with the code that would analyze them, before any score existed in the patients concerned (Section 2.4). Both use the myeloid to regulatory T-cell direction and the settings of Section 2.2 unchanged (Table 6, Figure 7). Every endpoint named in the two plans is reported in Supplementary Tables 4 and 5, and the placement in each patient in Supplementary Data Sheet 5.

**Figure 7.**
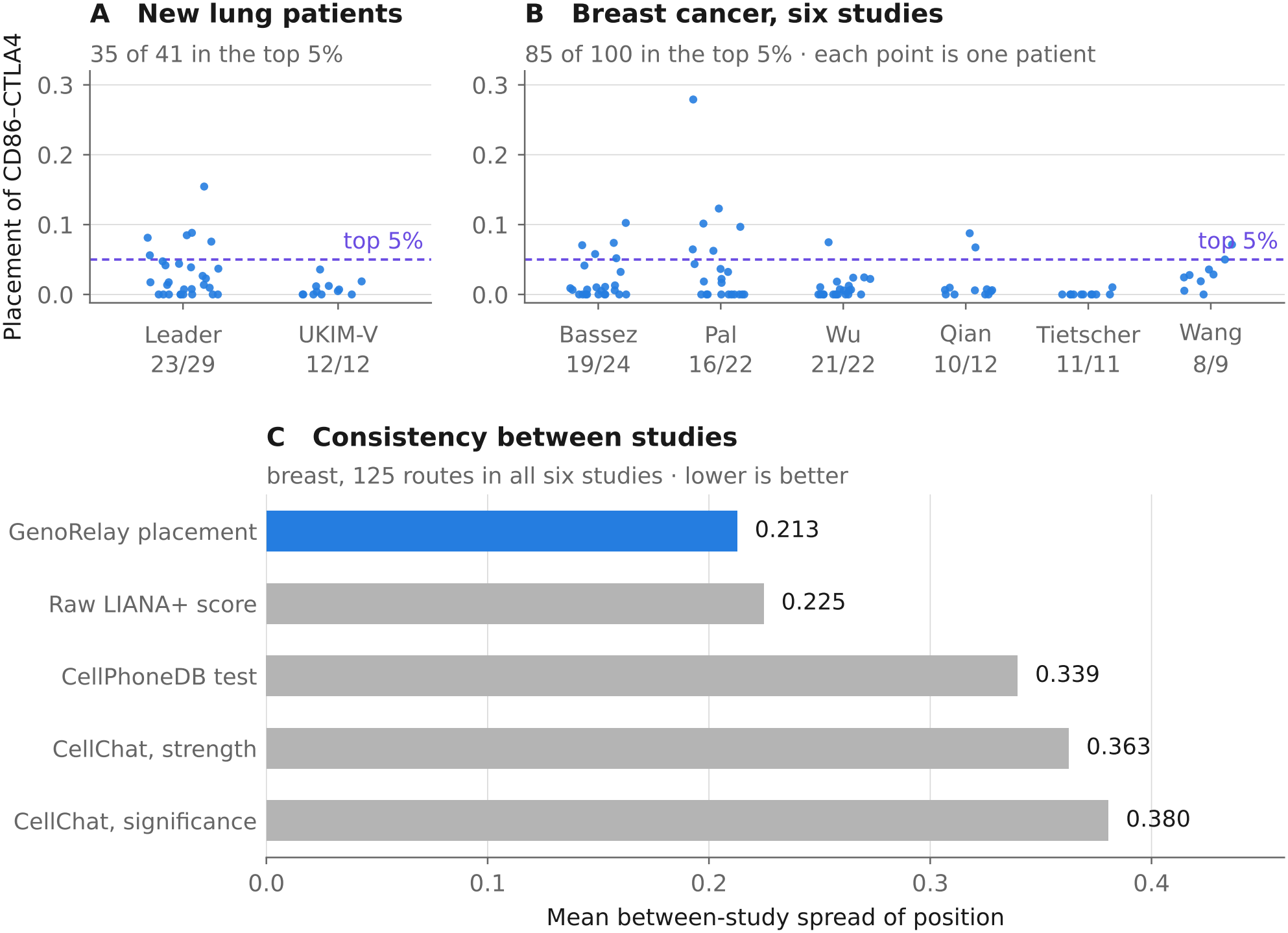
External validation. (A) Placement of CD86-CTLA4 in each of the 41 new lung patients, by study, against the 5 percent cutoff of the locked plan; 35 of 41 patients meet it, 23 of 29 in the Leader study and 12 of 12 in the UKIM-V study. (B) The same in breast cancer; 85 of the 100 patients in whom the route is detected meet the cutoff, and the result holds in each of the six studies. The count under each study is the number of patients in the most distinctive 5 percent over the number detecting the route. (C) Consistency between the six breast studies for the 125 routes detected in all of them: mean range of a route’s position across studies, 0.213 for GenoRelay placement against 0.225 for the raw LIANA+ score, 0.339 for the CellPhoneDB test, 0.363 for CellChat by communication probability and 0.380 for CellChat by significant-donor count. Lower is more consistent.

**Table 6.** External validation under two plans fixed before any score existed.

|  | New lung patients (set 5) | Breast cancer (set 6) |
|---|---|---|
| Patients, studies | 41, 2 | 104, 6 |
| Role of the CD86-CTLA4 rule in the plan | primary endpoint | secondary endpoint, positive control |
| CD86-CTLA4 detected | 41 of 41 | 100 of 104 |
| **CD86-CTLA4 in the most distinctive 5%** | **35 of 41** | **85 of 100** |
| Exact 95% interval | 0.708 to 0.944 | 0.765 to 0.914 |
| Binomial P against 0.05 | 9.7 × 10<sup>−40</sup> | 3.1 × 10<sup>−94</sup> |
| Met in each study | 23/29, 12/12 | 19/24, 16/22, 21/22, 10/12, 11/11, 8/9 |
| Position of CD86-CTLA4 by distinctiveness | 3 of 217 | 2 of 262 |
| Matched support, CD86-CTLA4 | 41 of 41 | 100 of 100 |
| Matched support, APP-CD74 | 0 of 40 | 0 of 77 |
| Position of APP-CD74 by distinctiveness | 211 of 217 | 219 of 262 |
| Routes in at least 90% of patients: number, share of the list spanned | 60, 96% | 11, 81% |
| Between-study spread, placement against raw score, orderable routes | 0.1213 against 0.1287 (151 routes) | 0.2711 against 0.2816 (99 routes) |
| Difference and 95% interval | −0.0075 (−0.0300 to 0.0027) | −0.0105 (−0.0370 to 0.0240) |
| Prespecified comparison | descriptive, no rule | Primary. Interval includes zero. |
| Between-study spread, placement against raw score, all routes | 0.0973 against 0.0999 (187 routes) | 0.2127 against 0.2247 (125 routes) |
| Difference and 95% interval | −0.0026 (−0.0192 to 0.0061) | −0.0120 (−0.0223 to 0.0225) |
| Between-study spread, all routes: CellPhoneDB test, CellChat | 0.129, not run | 0.339, 0.363 and 0.380 |

For breast the studies are, in order, Bassez, Pal, Wu, Qian, Tietscher and Wang; for lung, Leader and UKIM-V. The CellChat figures are by communication probability and by significance count. Intervals for the differences are from 2,000 bootstrap resamples of patients within study.

**Table 7.** Between-study consistency of route rankings in six cancers, over all shared routes and over the routes the aggregate score orders.

| Cancer | Patients, studies | Routes | Placement | Aggregate | Probability | Orderable | Place. | Aggr. |
|---|---|---|---|---|---|---|---|---|
| Lung | 34, 5 | 81 | 0.307 | 0.299 | 0.378 | 42 | **0.273** | 0.275 |
| Breast | 104, 6 | 125 | **0.208** | 0.217 | 0.365 | 81 | **0.195** | 0.198 |
| Head and neck | 40, 5 | 111 | 0.316 | 0.316 | 0.376 | 66 | **0.277** | 0.289 |
| Ovarian | 16, 4 | 257 | 0.301 | 0.289 | 0.364 | 120 | **0.209** | 0.216 |
| Colorectal | 105, 4 | 197 | 0.158 | 0.132 | 0.245 | 122 | 0.141 | 0.141 |
| Pancreatic | 52, 4 | 248 | 0.189 | 0.160 | 0.216 | 135 | **0.153** | 0.171 |

Mean quantile range across the studies of a panel, over the routes detected in at least 10 percent of its patients and present in every one of its studies. A smaller value means the route lands in the same place wherever it is measured. The last three columns repeat the comparison over the routes that the aggregate score separates. A route leaves that subset when its cohort median equals the least specific value that score assigns in at least one study of the panel. Within such a study it shares a single position with every other route sitting at that value, so its position there is set by how many routes share the value rather than by how distinctive it was, and its range across the studies inherits that. Place. and Aggr. are those two columns. The two head and neck entries in the first two value columns differ by 0.00003 and the two colorectal entries in the last two by 0.00006, so each pair is printed at the same three decimals. Every value in this table is a reanalysis on one common scale, computed from Supplementary Data Sheet 7 by the script described there, and none is carried over from an earlier table. The lung row therefore reproduces Table 4, while the breast figures differ from the between-study spreads in Table 6, 0.2127 for placement and 0.2247 for the aggregate score: that comparison is a prespecified endpoint of its own plan, ranks each study's list in a different order and is reported unchanged there. The colorectal and pancreatic rows are the four-study panels of sets 11 and 12; the single-study analyses of sets 8 and 10 cannot enter a between-study comparison and are reported in Table 8 and in Section 3.13.

#### New lung patients

The first plan repeats the endpoint of Section 3.3, word for word, in 41 patients from two studies that contributed nothing to any earlier ranking. It was met. CD86-CTLA4 was detected in all 41 patients and placed in the most distinctive 5 percent of its patient’s routes in **35 of 41** (85.4 percent, exact 95 percent interval 70.8 to 94.4; P = 9.7 × 10^−40^), 23 of 29 in one study and 12 of 12 in the other. The plan also fixed a test of size, a lower confidence limit above one half, as its criterion for a result comparable in size to the 31 of 34 of Section 3.3, and that criterion was met. CD86-CTLA4 was more distinctive than APP-CD74 in 40 of the 40 patients carrying both (one-sided sign test as planned, P = 9.1 × 10^−13^), with matched support in 41 of 41 against 0 of 40. With cells from sorted or CD2-enriched preparations removed, 37 patients remained eligible and the endpoint was met in 32. We detected CD80-CTLA4 in 14 of 41 patients (34 percent). The secondary endpoint required detection in at least 21 patients. Sixty routes were detected in at least nine tenths of these patients, and their positions by distinctiveness spanned 96 percent of the list, the pattern of Section 3.1.

#### Breast cancer

The primary analysis included 104 patients from six studies in a breast cancer atlas that we had not previously analyzed. We compared the spread of ranks across studies for the 99 routes present in every study that the raw LIANA+ score could order. Mean spread was 0.2711 with GenoRelay placement and 0.2816 with raw LIANA+ (difference −0.0105, 95 percent bootstrap interval −0.0370 to 0.0240). The plan required the entire interval to fall below zero to establish greater consistency with placement or above zero to establish greater consistency with raw scores. The interval included zero. Across all 125 shared routes, mean spread was 0.2127 and 0.2247, respectively (difference −0.0120, 95 percent interval −0.0223 to 0.0225).

The plan’s first secondary endpoint was the CD86-CTLA4 rule of Section 3.3, applied unchanged as a positive control. CD86-CTLA4 was detected in 100 of the 104 patients and placed in the most distinctive 5 percent in **85 of those 100** (85.0 percent, exact interval 76.5 to 91.4; P = 3.1 × 10^−94^), and in every study separately: 19 of 24, 16 of 22, 21 of 22, 10 of 12, 11 of 11 and 8 of 9. It was second of 262 routes by distinctiveness, with matched support in 100 of 100 patients; CD80-CTLA4 had support in 40 of 40. APP-CD74 was 219th of 262 with support in **0 of 77**, the same zero as in lung. Eleven routes were detected in at least nine tenths of patients and their positions spanned 81 percent of the list.

Between-study consistency was compared with the other tools on the same 125 routes. The mean spread was 0.213 for placement, 0.225 for the raw LIANA+ score, 0.339 for the share of patients significant under the CellPhoneDB test, 0.363 for CellChat by communication probability and 0.380 for CellChat by significance count. In breast cancer as in the five lung cohorts of Section 3.8, placement was more consistent across studies than either CellChat summary or the CellPhoneDB test. The matched statistic again had a smaller spread than its random-reference control, 0.229 against 0.237, and was the lower in 90 percent of 200 reference draws. Under one permutation of the compartment labels, CD86-CTLA4 was detected in 9 patients and placed in the top 5 percent in 2, against 85 of 100 under the real labels, while the median number of routes per patient rose from 135 to 191. Leaving each study out in turn gave differences between −0.031 and −0.002 for the primary comparison, and removing plasmacytoid dendritic cells from the myeloid compartment gave −0.015.

The CD86-CTLA4 rule has therefore been applied three times to patients in whom no ranking existed when it was fixed, and was met in 31 of 34, 35 of 41 and 85 of 100 of them, across thirteen studies and two cancers. Every analysis reported here is listed with its plan and its outcome in Supplementary Table 6.

### 3.13 The same comparisons in six cancers

Sections 3.7 and 3.8 set the measure beside CellChat in lung, and Section 3.12 repeats the between-study comparison in breast. The same two comparisons were made in head and neck squamous carcinoma, colorectal adenocarcinoma, high-grade serous ovarian carcinoma and pancreatic ductal adenocarcinoma, with the resource, the detection rule, the permutation count and the seed of Section 2.1 throughout, and the summaries computed by a second implementation on the same inputs. The head and neck and ovarian panels, and the recomputation of the lung and breast rows on the common scale of Table 7, were made after the results of Sections 3.3 and 3.8 had been seen. The colorectal and pancreatic panels of sets 11 and 12 follow a plan sealed before either was scored: the plan text, the patient list and the code were hashed at 06:27:55 UTC on 28 December 2026 and the first pancreatic patient was scored 19 seconds later, a correction to the colorectal matrix preparation was recorded at 06:38:41 while no colorectal patient had been scored, and the colorectal list was sealed at 06:39:52 with its first patient scored 13 seconds after that. The digests are in Supplementary Table 6, the plan in Supplementary Section S9, and the resampling intervals and the twelve planned sensitivity analyses of those two panels in Supplementary Table 13. The prespecified analyses of Sections 3.2, 3.3 and 3.12 stand as reported. The position of the route under examination in each panel is Table 8, and the between-study comparison is Table 7.

**Table 8.** Position of the route under examination in each panel where both scores were computed for every patient.

| Panel | Route | Patients, studies | Eligible routes | Place. | Aggr. | Prob. | Most distinctive 5%, placement | Most distinctive 5%, probability |
|---|---|---|---|---|---|---|---|---|
| Lung | CD86-CTLA4 | 34, 5 | 253 | 1 | 2 | 18 | 31 of 34 | 5 of 34 |
| Head and neck | CD86-CTLA4 | 40, 5 | 260 | 1 | 2 | 26 | 39 of 40 | 3 of 40 |
| Colorectal, four studies | CD86-CTLA4 | 105, 4 | 250 | 2 | 2 | 18 | 76 of 103 | 11 of 103 |
| Colorectal, set 8 | CD86-CTLA4 | 61, 1 | 231 | 1 | 1 | 18 | 40 of 61 | 4 of 61 |
| Ovarian, discovery | CD24-SIGLEC10 | 30, 1 | 343 | 2 | 1 | 76 | 26 of 29 | 0 of 29 |
| Ovarian, validation | CD24-SIGLEC10 | 16, 4 | 437 | 3 | 3 | 101 | 12 of 14 | 0 of 14 |
| Pancreas, four studies | CXCL12-CXCR4 | 52, 4 | 358 | 3 | 4 | 33 | 26 of 50 | 6 of 50 |
| Pancreas, by region | CXCL12-CXCR4 | 58 regions, 1 | 328 | 5 | 5 | 22 | 24 of 55 | 14 of 55 |

Positions are among the eligible routes of that panel, by median placement (Place.), by median LIANA+ aggregate specificity score (Aggr.) and by mean communication probability (Prob.); equal values take the first occupied position. The ovarian rows use the 50 percent detection floor of Section 3.13, for every scale alike, and the rest the 10 percent floor of Section 2.5; the counts in the last two columns are of the patients detecting the route. The colorectal and pancreatic panels appear twice: once as the four-study panels of sets 11 and 12, whose plan was sealed before scoring, and once as the single-study analyses of sets 8 and 10, which are reported unchanged under their own mappings and under their own units, the region rather than the patient. The breast panel carries a between-study comparison rather than a per-patient one and is in Table 6. Every value is reprinted from Supplementary Data Sheet 6 or 7 by the scripts described there, and the complete per-panel table, including APP-CD74 and HLA-B-CD3D, is Supplementary Table 9.

In head and neck squamous carcinoma, 227,816 cells from 44 donors in five studies, of whom 40 met the eligibility rule of Section 2.3 in primary tumor tissue, CD86-CTLA4 is first of 260 eligible myeloid-to-regulatory-T-cell routes on median placement, 0.0000, and lies in the most distinctive 5 percent of its donor’s routes in 39 of 40 donors (P = 6.9 × 10^−50^, one-sided binomial against 0.05) with matched support in 40 of 40. In the 105 colorectal patients of set 11, drawn from four studies, it is detected in 103 and stands second of 250 eligible routes on placement and on the aggregate score and 18th on the communication probability, with the most distinctive 5 percent reached in 76 of the 103 patients detecting it against 11 of 103 by the probability; taken one study at a time, placement puts it first in each of the four and the aggregate score first in two of them. In the 61 donors of set 8 (21), scored under that set’s own mapping, it is first of 231 eligible routes with a median placement of 0.0147 and matched support in 60 of 61 donors. APP-CD74 is detected in 40 of 40 and 58 of 61 donors of those two panels and carries matched support in none of them, with median placements of 0.831 and 0.845 and positions of 204 of 260 and 222 of 231. The route that Section 3.3 named in advance therefore reaches the most distinctive 5 percent in 31 of 34, 35 of 41, 85 of 100, 39 of 40 and 76 of 103 of the patients detecting it across five panels in four cancers; in the 61 colorectal donors of set 8, 40 met it against the 41 that the positive-control criterion of that analysis required, while the four screening criteria of its plan were met in full.

In high-grade serous ovarian carcinoma the route the measure places highest outside the most frequently detected tenth of the list is CD24-SIGLEC10, second of 343 routes in a 30-donor discovery panel (22) and third of 437 in 16 further donors from four studies, with matched support in 29 of 29 and 14 of 14 donors detecting it and the most distinctive 5 percent reached in 26 of 29 and 12 of 14. That axis has been established experimentally as a macrophage checkpoint in ovarian cancer (23). The communication probability places it 76th and 101st in the same two panels. Both sets of positions for this panel, for every scale, are quoted at a 50 percent detection floor, which in 30 and 16 patients is the filter comparable to the 10 percent floor used in the larger panels; at the 10 percent floor the positions on placement are third of 661 and fifth of 788. The aggregate score places this route first and third in the two panels, so these positions separate placement from the communication probability and not from the score placement is computed from.

In pancreatic ductal adenocarcinoma the route under examination is CXCL12-CXCR4, which the discovery panel of Section 3.3 placed first in the stromal-to-T-cell direction. In the 52 patients of set 12, drawn from four studies, it is detected in 50 and stands third of 358 eligible fibroblast-to-T-cell routes on placement, fourth on the aggregate score and 33rd on the communication probability, with the most distinctive 5 percent reached in 26 of the 50 patients detecting it against 6 of 50 by the probability, and the probability exactly zero in 8 of those 50. In the 58 regions of set 10 (24) it is fifth of 328 eligible routes on both placement and the aggregate score and 22nd on the probability, and over 2,000 resampled pairs of regions from the same patient the mean overlap between the two shortlists of the ten highest-placed pairs is 81.5 percent for placement and 95.9 percent for the communication probability.

Between-study consistency was measured as in Section 3.8 in all six panels (Table 7). Both specificity summaries have a smaller between-study range than the communication probability in every panel, and as Section 3.8 states for lung, that consistency belongs to the specificity scale rather than to placement alone. What separates the two specificity summaries is how much of each list they order. Across the six panels the routes a study shares with the rest of its panel admit 424,545 pairwise comparisons; the aggregate score gives both routes of 44,082 of those pairs the same value, and so orders neither against the other. Placement separates 37,017 of them, 84.0 percent, and ties 556 of the 380,463 pairs the aggregate score had already separated, 0.15 percent. Ties fall in all 28 studies and rise in none, and the reduction within a panel runs from 70 percent in ovarian to 93 percent in colorectal carcinoma. These are comparisons between routes rather than independent observations, and the decomposition was made after the panels had been scored, so it is exploratory; separating two tied routes settles which of them the scale puts first, not which of them a reader should carry forward.

Over all shared routes the two specificity summaries sit within 0.030 of each other in every panel, with placement ahead in breast. Over the routes the aggregate score orders, placement has the smaller range in five of the six panels: 0.273 against 0.275 in lung, 0.195 against 0.198 in breast, 0.277 against 0.289 in head and neck, 0.209 against 0.216 in ovarian and 0.153 against 0.171 in pancreatic carcinoma, the two standing at 0.141 in colorectal carcinoma. This is the behavior the component analysis of Section 3.11 measured in the 343-patient cohort, where 66 of 217 routes sat at that same ceiling and placement had the smaller spread on the 151 that were orderable.

The two sealed panels were carried through the twelve sensitivity analyses their plans name, and the pancreatic result holds in all of them. On the routes the aggregate score orders, placement has the smaller range in all seven pancreatic variations: 0.153 against 0.171 in the primary analysis, 0.137 against 0.152 when the material examined in an earlier panel of this paper is set aside, leaving 35 patients in three studies, 0.145 against 0.157 at a floor of 25 sender and 25 receiver cells, 0.161 against 0.172 in the 36 untreated patients, 0.157 against 0.175 with one specimen dropped, 0.153 against 0.172 under the region rule of set 10, and 0.166 against 0.187 at a detection floor of 25 percent, margins of 0.011 to 0.021. Those variations move the patient selection, the cell-count floor, the treatment status, the specimen composition and the detection floor, and the order holds under each of them. The same comparison in colorectal carcinoma favours placement in two of the five variations, its primary analysis separating the two scales by 0.000055. Over the whole shared list the aggregate score keeps the smaller range in all twelve, so these analyses establish the stability of the result on the orderable subset and carry no claim over the full list. The twelve rows are in Supplementary Table 13.

The two scales differ in what they place first, and they differ in the same way in each cancer. Ranked by communication probability, CellChat returns HLA-B-CD3D first of 253 routes in lung, first of 231 in colorectal and first of 260 in head and neck carcinoma, and places that route in the most distinctive 5 percent of 16 of 16, 61 of 61 and 39 of 40 donors detecting it; placement puts it 89th, 77th and 90th and in that bracket for no donor, no donor and one donor. HLA-B is transcribed by almost every nucleated cell and CD3D by every T cell, which is the behavior Section 3.9 measures as a shortage of comparable references. The communication probability is also exactly zero for 8 of 61 colorectal and 2 of 40 head and neck CD86-CTLA4 observations and for 27 of 58 and 21 of 40 APP-CD74 observations that pass its own detection rule, an aggregation property of that statistic, so a position in a cohort list summarises a set of donor values that includes zeros.

Per-route scores for every panel, the cell mappings, the atlas accessions and scripts that regenerate every value in this section with the standard library alone are in Supplementary Data Sheets 6 and 7.

## 4 DISCUSSION

The contribution here is narrow and we state it precisely. GenoRelay does not propose drug targets and does not predict trial outcomes. It answers one question: given a nominated signal, is it distinctive inside each patient relative to signals of similar abundance, and in how many patients can that question even be asked. That question was previously answered, where it was answered at all, by counting patients, which cannot distinguish a route that recurs because it is distinctive from one that recurs because both of its genes are everywhere.

The APP-CD74 result is the clearest demonstration. It was detected in all 49 donors of the discovery panel, where a list built by counting places it first, and in most patients of every other set (30 of 34, 40 of 41 and 77 of 104 in the regulatory T-cell direction), yet it has matched-reference support in 0 of 215, 0 of 30 and 0 of 32 patients in the lung analyses, and in 0 of 40 and 0 of 77 in the two validation sets. CD86-CTLA4, by contrast, was supported in every patient that carried it in the same three regulatory T-cell sets: 34 of 34, 41 of 41 and 100 of 100.

The CTLA-4 result shows the converse under pre-specification. We are careful about what it means. CTLA-4 is expressed constitutively and at high level by regulatory T cells (31), and enrichment in the receiving cell type is close to what this method defines as distinctive, so the method is doing what it was built to do. The claim is that what it was built to do recovers the approved axis while recurrence counting, in the CD8 direction, places the same axis 143rd, and that it does so reproducibly: one rule, fixed in advance, was met in 31 of 34, 35 of 41 and 85 of 100 patients across thirteen studies and two cancers. CellChat’s permutation test also ranks the axis near the top (Section 3.7); what GenoRelay adds is the per-patient verdict, the stated coverage of that verdict and the consistency of the position from one study to the next.

Four properties measured here are what we would ask of any such tool, and they are the part of this work most likely to outlast the particular routes it was tested on. The ranking is more consistent between independent studies than CellChat’s summaries or the CellPhoneDB test, across five lung cohorts and again across six breast cancer studies. Its own steps were measured against the score they start from: placement within the patient was more reproducible than the raw score on the routes that score can order, and expression-matched references were more reproducible than random ones. It reports, for every route, whether a comparable route existed in that patient at all, and routes with few comparable references are over-represented among those a permutation test calls significant in at least half of their detecting donors: 9 of the 19 routes whose median is below five, against 44 of the other 234 (Section 3.9). And it loses its answer when the compartment labels are shuffled, while a detection-based ranking sees almost twice as many routes after that shuffle.

The scope of the measure is equally definite. It is a measure of distinctiveness and not of clinical value: NECTIN2-TIGIT, whose agent failed in phase 3, is tenth in the regulatory T-cell direction. The comparison of placement with the raw score, clear in 343 patients on the routes the raw score can order, was in the same direction but not resolved across six breast studies, so the size of that gain in other tissues remains to be measured with more studies. Within one patient, placement keeps the order of the raw score, so the repeated position of CD86-CTLA4 is evidence about that route and about the specificity scale; what the tool’s own steps add is the quantity measured in Section 3.11. All results are for the LIANA+ consensus aggregate on which placement is computed and should not be assumed to carry over to other scoring engines. The PD-1 axis could not be assessed in droplet-based data, in which its two genes are rarely co-detected.

### Related work

Tools for this problem answer complementary questions. ULMnet infers which cells were physically associated, by deconvoluting multiplets in the same droplet data, and is checked against sorted cell pairs and matched spatial sections (32); it asks which cells were in contact, where the question here is which of the inferred signals stands out inside a patient once abundance is matched. The coinhibitory axes that single-cell and spatial work reports as intensifying with histological progression in lung adenocarcinoma, PD-L1 to PD-1, PVR to TIGIT and NECTIN2 to TIGIT (33), include two of the six routes in the panel used here; that study compares histological patterns rather than patients and defines its cell populations differently, and what is added here is an ordering within each patient with the coverage of that ordering stated.

### Scalability

The ranking functions are linear in the number of route rows and quadratic only within each patient’s own route list, which is small. On one core of an ordinary machine, the 343-patient table used in Section 3.2, 43,444 rows, loads in 0.6 s, placement for all 343 patients takes 0.16 s, and the full decision table for a three-route panel, including matched references in every patient, takes 7.0 s at a peak of 153 MB. Deciding every route rather than a panel, 560 distinct routes across the same 343 patients, takes 4.5 min at the same memory. Patients are processed one at a time and never pooled. The optional scoring step is the expensive half and is LIANA+’s cost, not the package’s: a median of 4.8 s per donor, 2.8 min for the 34-donor cohort of Section 3.3.

### Limitations

The replication cohort is a single atlas from two hospitals on a probe-based platform. Sets 3 and 4 are 34 and 38 donors from the same studies as the discovery panel and test an unexamined direction rather than new patients, which is why the endpoint was repeated in sets 5 and 6. Compartment definitions follow the depositing authors’ labels and a different labelling would give different eligible donors. The matched-reference comparison depends on the scale factors chosen for matching, and the number of genuinely close references is low for broadly expressed routes: for APP-CD74 the median was 9 close references of 20 in the regulatory T-cell direction, 7.5 in the CD8 direction and 2 in breast, reflecting that almost no route matches a receptor as widely detected as CD74. Nothing here involves functional or spatial validation of any route, which recent work in this area treats as the complement to inference from expression alone (34). No comparison reported here shows that a shortlist taken from one scale holds more routes a reader would go on to confirm than a shortlist taken from another: what Section 3.13 measures is how much of a list each scale orders and how consistently it orders it, which is a property of the ranking and not of the biology behind it. Earlier stromal-to-T-cell analyses showed limited predictive value for spatial localization; the present study evaluates the reproducibility of interaction rankings across patients and cohorts.

### Availability as a reproducibility statement

Every number in this manuscript comes from a saved table, and the validation script in the repository recomputes the thirteen headline numbers of Section 3.2 from raw route tables. The analysis plans, and the code hashed with the plans for sets 5 and 6, are in the repository (Section 2.4).

## CONFLICT OF INTEREST STATEMENT

The authors declare that the research was conducted in the absence of any commercial or financial relationships that could be construed as a potential conflict of interest.

## ETHICS STATEMENT

This study analyzed previously published, de-identified human data obtained from public repositories. In accordance with local legislation and institutional requirements, ethical review and approval and written informed consent were not required, because no new human data were collected and no participants were recruited. Ethical approval and participant consent for each contributing cohort are reported in its original publication.

## AUTHOR CONTRIBUTIONS

A.R.: Conceptualization, Data curation, Formal analysis, Investigation, Methodology, Software, Validation, Visualization, Writing - original draft. M.T.I.: Supervision, Project administration, Writing - review & editing. Both authors read and approved the submitted version.

## FUNDING

The authors declare that no financial support was received for the research or for the publication of this article.

## SUPPLEMENTARY MATERIAL

The Supplementary Material for this article comprises one document, with the analysis plans in standardized terminology (Section S1) and Supplementary Tables 1 to 13, and seven data files, Supplementary Data Sheets 1 to 7.

## DATA AVAILABILITY STATEMENT

All patient data are previously published and publicly available. The replication atlas is deposited at Zenodo (record 22755373). The histologic-subtype cohort is CELLxGENE collection 0bebef1a-4607-4584-9070-dacf89a0d635, dataset 229e74ee-9b3e-4ab2-bddb-9eccbac85b48. The remaining cohorts are He (CRA001963), Lambrechts (E-MTAB-6149), Laughney (GSE123902), Wu (GSE148071), Kim (GSE131907), Zilionis (GSE127465), Song (GSE117570), Maroni (GSE136246) and Yang (GSE171145). The per-donor tables of the discovery panel are archived in the GenoRelay repository under `discovery_panel/`, with a script that recomputes from them the values quoted here. The 41 new lung patients are the Leader and UKIM-V studies of the extended lung cancer atlas, CELLxGENE collection edb893ee-4066-4128-9aec-5eb2b03f8287. The breast cancer atlas is CELLxGENE collection 9432ae97-4803-4b9f-8f64-2b41e42ad3cb, dataset de5416ef-bbfa-41f3-99d4-01a3554173f5. The four cancers of Section 3.13 are the global HPV-negative head and neck atlas, CELLxGENE dataset 60acb72d-4935-4bb2-80b4-3700a6a527f8; the integrated colorectal atlas, CELLxGENE dataset 16023185-de21-4c0d-a9c8-73abdd52d142, whose contributing studies are Pelka (GSE178341), Lee (GSE132465), Joanito (Synapse syn26844071) and Uhlitz (GSE166555); the ovarian cohorts MSK SPECTRUM, GSE192898, GSE232314, GSE173682 and GSE184880, with GSE165897 as the metastatic set; and the pancreatic atlas hosted at the UCSC Cell Browser (`pdac-atlas`), whose contributing studies are Cui Zhou, Werba (GSE205013), Steele (GSE155698) and Chen (GSE212966). Their per-patient route scores are Supplementary Data Sheets 6 and 7, and the patients each study contributed to the colorectal and pancreatic panels are counted in Supplementary Table 10. No new patient data were generated.

## CODE AVAILABILITY

GenoRelay is available at https://github.com/lxfr0/GenoRelay under the MIT license and archived at Zenodo, https://doi.org/10.5281/zenodo.25655056 (concept DOI, which resolves to the most recent archived version; the release described here is version 0.3.4, tagged `v0.3.4`, https://doi.org/10.5281/zenodo.25710843). The repository contains the package, 58 tests, the synthetic example cohort, the analysis plans with their digests and timestamps, the validation script that reproduces the thirteen headline numbers of Section 3.2, the script that regenerates the component analysis of Section 3.11, the external validation code of Section 3.12 with a guide to running it, the archived per-donor tables of the discovery panel with a script that recomputes the values quoted from them, and the two cross-cancer score tables of Section 3.13 with the scripts that reprint every value in that section, including the tie decomposition and the orderable-route comparison. Software versions and scoring parameters are listed in Supplementary Table 7.

## RELATIONSHIP TO PREVIOUS WORK

Two of the routes in the panel used here, CXCL12-CXCR4 and SPP1-CD44, were nominated as immune-evasion axes in earlier cross-cancer work by overlapping authors (35), which also used expression matching as its control, binning genes by global mean expression and comparing enrichment against 1,000 matched random gene sets. This manuscript carries that control down two levels, from a gene set in a cohort to a single route in a single patient, where it can be reported per patient together with the number of comparable references that existed. The software, the 343-patient replication, the pre-specified endpoints, the matched-reference decision table, the component analysis and the external validation in new lung patients and in breast cancer are introduced here.

## Notes

https://github.com/lxfr0/GenoRelay

https://doi.org/10.5281/zenodo.25655056

### Competing Interest Statement

The authors have declared no competing interest.

