## Supplementary Material for "GenoRelay: ranking cell-cell signals by within-patient distinctiveness in single-cell data"

Sections S1 to S9 present the analysis plans, donor-level results, component and external validation analyses, endpoint decisions, software environment, comparison with CellChat and the cross-cancer comparison. This supplement includes Supplementary Tables 1 to 13 and seven data sheets.

---

#### Supplementary Data Files

| File | Contents |
| --- | --- |
| Data Sheet 1 (`Data_Sheet_1_per_donor_lung.csv`) | The per-donor values of Supplementary Tables 1 and 2, as one table with a direction column. A route not detected in a donor is written NA. |
| Data Sheet 2 (`Data_Sheet_2_route_coverage.csv`) | All 253 routes of the myeloid to regulatory T-cell direction: donors detecting, median placement, position, donors supported, donors unknown, median close references, and CellChat's significant-donor count. Each route is scored on its own here; the support counts quoted in the main text for the six-route panel exclude the other panel routes from the reference pool, which changes SPP1-CD44 (9 of 33 in the panel, 3 of 33 alone) and no other panel route. |
| Data Sheet 3 (`Data_Sheet_3_tools_all_routes.csv`) | The comparison of Section 3.7 for all 253 routes: CellChat position by significance and by strength, GenoRelay position, and recurrence position. Routes with equal values share the better position. |
| Data Sheet 4 (`Data_Sheet_4_between_cohort_ranges.csv`) | The 81 routes detected in all five lung cohorts, with the between-cohort range of each ordering (Section 3.8). |
| Data Sheet 5 (`Data_Sheet_5_validation_per_patient.csv`) | Placement of CD86-CTLA4 in each of the 41 new lung patients and the 104 breast cancer patients of Section 3.12. |
| Data Sheet 6 (`Data_Sheet_6_cross_cancer_scores.zip`) | One row per patient and route for the nine panels of Section 3.13, 74,248 rows in six cancers, with the LIANA+ aggregate specificity score and the CellChat communication probability for each. The archive holds the table as `Data_Sheet_6_cross_cancer_scores.csv.gz` together with the two scripts that read it and their recorded output. `regenerate_section_3_13.py` reprints every number in Section 3.13 and Table 7 from this file with the standard library alone, and reproduces the lung values of Table 4 and the breast position and patient count of Table 6 as a check. `orderable_route_check.py` prints the last three columns of Table 7. |
| Data Sheet 7 (`Data_Sheet_7_six_cancer_scores.zip`) | One row per patient and route for the six harmonised panels of Table 7, 57,014 rows in six cancers, with the LIANA+ aggregate specificity score and the CellChat communication probability for each. The archive holds the table as `Data_Sheet_7_six_cancer_scores.csv.gz` together with the script that reads it and its recorded output. That script, named `regenerate_table_9.py` after the table's number in the software release, reprints every value of Table 7, the two four-study rows of Table 8, the tie decomposition of Section 3.13 and the patient counts of Supplementary Table 10 from this file with the standard library alone, and reproduces the lung values of Table 4 as a check on the convention. |

All seven are generated by scripts from the deposited route tables.

---

#### S1. Analysis plans

Each plan was timestamped with `date -u` before the ranking it governs existed in the patients concerned. The three plans that carry a SHA-256 digest, S1.4, S1.5 and S1.6, are reproduced here word for word, so the plan file in the repository under `plans/` reproduces that digest with `sha256sum -c`. In S1.1, S1.2 and S1.3, which carry timestamps only, the labels for detection thresholds and bootstrap intervals have been standardized; the questions, eligibility rules, endpoints, decision rules and numerical criteria are unchanged. For the plans of S1.5 and S1.6 the analysis code was hashed together with the plan, and its digests are listed after S1.6. The plan of S1.4 was written after the endpoints of S1.1 to S1.3 had been analyzed and is labeled post hoc wherever it appears. Numbers quoted inside a plan are those known when it was written. The plans of S1.1, S1.2 and S1.3 are given with their timestamps only: a few words in each, describing where the starting claim came from, were changed after the analysis. Nothing concerning the question, the eligibility rule, the endpoints or the decision rule was altered.

##### S1.1 Replication in the 343-patient atlas (Section 3.2)

Written 2026-12-26T05:02:50Z

```
# Plan: does GenoRelay's central result repeat in the German lung atlas?

Fixed before any signal result from the German atlas was looked at. One patient (LC289) was run only
to time the code;
I read its cell counts and run time, not its signal rows.

## Claim under test (49 donors, 8 cohorts)
In stromal-to-T-cell signalling, APP-CD74 is the most widely detected pair but is not specific, while
CXCL12-CXCR4 is specific.
Original numbers at the 10% detection rule: CXCL12-CXCR4 better than APP-CD74 on LIANA specificity in
42 of 42 donors;
median placement 0.064 against 0.823; detected in 42 of 49 against 49 of 49. CXCL14-CXCR4 median
0.133.
GenoRelay v2 joint support: 39, 26 and 0 of 49.

## Data
German atlas (LuCaS+, Zenodo 22755373), Berlin and Cologne, 365 patients with the authors' cell
labels. Never used for this question.
Histology and hospital from the paper's Extended Data table.

## Method: the original pipeline, unchanged where possible
Same as analysis_v2/scripts/50_liana_consensus.py: LIANA+ 2.1.2 rank aggregation per patient,
consensus resource, 10% detection rule,
at least 10 cells per group, 100 label permutations, seed 1337, counts scaled to 10,000 and
log-transformed.
Placement = (rank - 1) / (n - 1) of the LIANA specificity rank among that patient's
expression-eligible stromal-to-T routes. Lower is more specific.
Cell groups mapped to the original compartments:
Stromal = fibroblasts (all CAF types), pericytes, other stromal cells; T = all T-cell labels; NK;
B_plasma; Myeloid; Mast;
Endothelial = all endothelial labels; Epithelial = tumour and normal epithelial cells. Cells labelled
"Mixed" are left out.
Eligible patient: at least 10 stromal and 10 T cells.

Declared differences from the original: authors' labels instead of GenoRefine labels; a probe-based
platform; squamous tumours exist in this
cohort (the discovery analysis was adenocarcinoma only); some patients had treatment before surgery.

## Primary test (adenocarcinoma patients, as in the discovery analysis)
Among patients where both pairs pass the detection rule: the share in which CXCL12-CXCR4 has the lower
specificity placement than APP-CD74.
- REPEATS: share at least 0.80, lower 95% bound (Wilson) above 0.50, and median placement of APP-CD74
at least 0.50 and above that of CXCL12-CXCR4.
- DOES NOT REPEAT: share 0.50 or less, or two-sided sign test P of 0.05 or more.
- Anything else: PARTLY.

## Secondary (all reported; no further pass rules except where stated)
```

```
1. Detection: share of eligible adenocarcinoma patients in which each pair passes the 10% rule.
"APP-CD74 is the more widely detected" repeats if its share is the higher.
2. CXCL14-CXCR4 against APP-CD74, same paired comparison (original 32 of 32).
3. GenoRelay v2 joint support with matched references, as in genorelay_v2 analysis_plan.md: up to 20
nearest non-panel stromal-to-T routes in the same
   patient, no shared gene, matched on the two detection proportions (scale 0.20) and two mean
   expressions (scale 0.75); supported if detected and
   matched placement at or below 0.20; fewer than 5 references = unknown. Repeats if the order is
   CXCL12-CXCR4 > CXCL14-CXCR4 > APP-CD74 and APP-CD74 is at or below 5% of eligible patients.
4. The same primary comparison in squamous patients, in all patients, and in Berlin and Cologne
separately.
5. The 5% detection rule (original 47 of 47).
6. LIANA magnitude rank, same comparison (original: no clear difference, 25 against 17).
7. The frozen panel of 16 pairs: detection count and median specificity placement per pair, and their
rank correlation over pairs scored in at least 5 patients (original +0.245 over 11 pairs).
8. Descriptive, labelled exploratory: across all stromal-to-T routes detected in at least 10% of
eligible adenocarcinoma patients, the rank correlation between
   how many patients show a route and its median specificity placement, and where CXCL12-CXCR4 sits.

## What will be said
The primary verdict as written above, whichever it is. A repeat is a replication of the earlier
result, not new biology.
```

##### S1.2 Myeloid to regulatory T-cell endpoint (Section 3.3)

Written 2026-12-26T07:18:56Z

```
# Pre-specified plan: does the CTLA-4 axis rank near the top of myeloid-to-regulatory-T routes in
independent cohorts?

Written before any ranking is computed in these cohorts. No myeloid-to-Treg LIANA+ output exists for
any of them at the time of writing.

## Why this test exists

On 2026-12-25 a worked example in 218 patients of the German LuCaS+ atlas put CD86-CTLA4 third and
CD80-CTLA4 sixth of 608 myeloid-to-Treg routes, while ranking the same routes by how many patients
detect them put APP-CD74 first and CD86-CTLA4 only 42nd. That observation was made AFTER looking at
the ranking, so it is post hoc, and the German atlas is spent for this question. This plan tests the
same claim in cohorts where the myeloid-to-Treg direction has never been examined.

## Data

External multi-cohort panel of the discovery analysis, cohorts that carry an explicit regulatory
T-cell label. The discovery analysis treated T cells as a single "T" compartment, so the
myeloid-to-Treg direction is unopened in all of them.

| cohort | source | status |
|---|---|---|
| He_CRA001963 | counts.h5ad from the benchmark folder | staged |
| Lambrechts_EMTAB6149 | same | staged |
| Laughney_GSE123902 | same | staged |
| Wu_GSE148071 | same | staged |
| Histologic_LUAD_CXG | CELLxGENE 229e74ee-9b3e-4ab2-bddb-9eccbac85b48 | included only if the download
finishes before the run; labels mapped with the project's own label_mapping.csv |

Kim_GSE131907 is EXCLUDED because it is the cohort used for discovery. Guo, Maroni, Yang
and Zilionis are excluded because they carry no regulatory T-cell label.

## Eligibility, fixed before the run
```

A donor is eligible when it has at least 10 myeloid cells and at least 10 regulatory T cells.
Counted before this plan was written: 16 donors qualify across the four staged cohorts
(He 5, Lambrechts 3, Laughney 4, Wu 4), median 610 to 1,836 myeloid and 20 to 457 Tregs per cohort.
Cell counts are not an outcome. No ranking has been computed.

#### Method, identical to the German run

LIANA+ 2.1.2, `rank_aggregate`, consensus resource (4,620 pairs), `expr_prop` 0.10, `min_cells` 10,
100 cell-label permutations, seed 1337, RRA aggregation, counts scaled to 10,000 per cell then log1p.
Each donor is scored on its own and donors are never pooled. Compartments: Myeloid = Macrophage,
Macrophage alveolar, Monocyte, DC mature, cDC1, cDC2, pDC, Neutrophils; Treg = T cell regulatory;
remaining labels map to Stromal, T, NK, B_plasma, Mast, Endothelial, Epithelial as in the project's
label_mapping.csv; "other" is dropped. The myeloid-to-Treg direction is extracted after all eligible
sender-receiver groups have been scored.

Placement of a route in a donor = (rank - 1) / (n - 1) of `specificity_rank` among that donor's
expression-eligible myeloid-to-Treg routes, ties averaged. Lower is more distinctive.

#### PRIMARY ENDPOINT, declared now

**CD86_CTLA4 lands in the top 5% of its donor's myeloid-to-Treg routes** (placement <= 0.05).

Null: a pre-specified arbitrary route lands in the top 5% with probability 0.05 in each donor, so the
count follows Binomial(n, 0.05) over the donors in which the route is detected.

**Decision rule, fixed:**
- REPEATS if the one-sided binomial p-value against that null is below 0.05 AND the route is detected
  in at least half of the eligible donors.
- BELOW DETECTION MINIMUM if detected in fewer than half of eligible donors, whatever the
  placements are. Poor detection is not evidence against the claim and will not be reported as such.
- DOES NOT REPEAT in every other case.

#### Secondary endpoints, also declared now

1. CD80_CTLA4, same rule, reported separately and never pooled with CD86_CTLA4.
2. The position of CD86_CTLA4 by median placement among all myeloid-to-Treg routes detected in at
   least a tenth of eligible donors, against its position when the same routes are ranked by how many
   donors detect them. The German contrast was 3rd of 608 against 42nd of 608.
3. APP_CD74's position on both orderings, as the comparator from the discovery analysis.
4. SPP1_CD44's placement. In the German data it was 140th of 608, against my prediction that it would
   lead. Reported whatever it shows.

#### Fixed in advance, to prevent later drift

- No other route will be promoted to a finding. Anything else interesting is labelled exploratory and
  reported as such, in the same message.
- Cohorts will not be dropped after seeing results. Per-cohort numbers are reported for all of them.
- The 5% cutoff and the detection rule will not be changed after the run. If CD86_CTLA4 lands just
  outside 5%, that is a failure of this endpoint and will be reported as one.
- Curation will be checked before anything is claimed: a route listed in very few of LIANA's 16
  resources will not be reported as a finding, as SPP1_CCR8 was not on 2026-12-25.
- This is a local analysis record, not a public preregistration.

#### What a positive result would and would not mean

It would mean a ranking method with no access to drug or outcome information places the one approved
T-cell-suppression axis in lung cancer besides PD-1 near the top of the myeloid-to-Treg direction, in
cohorts it has never seen, while recurrence ranking does not. It would NOT mean the method predicts
drug success, and it would not identify a new target. Sixteen donors is a small cohort and will be
stated as such.

##### S1.3 Myeloid to CD8 T-cell endpoint (Section 3.4)

Written 2026-12-26T07:28:40Z

```
# Pre-specified plan: does the PD-1 axis rank near the top of myeloid-to-CD8-T-cell routes?

Written 2026-12-26 before any myeloid-to-CD8 ranking exists in these cohorts. No such output exists
for any of them at the time of writing. Companion to the myeloid-to-Treg plan hashed at
2026-12-26T07:18:56Z (fd15b0e8...), whose primary endpoint repeated.

## Why this test exists

The myeloid-to-Treg test put the CTLA-4 axis first of 257 routes in 34 donors. A reviewer will
immediately ask about the OTHER approved axis in lung cancer, PD-L1 to PD-1. In the Treg direction it
was detected in only 2 of 34 donors with median placement 0.557, which is unsurprising because PD-1 is
carried mainly by exhausted CD8 T cells, not by regulatory T cells. The axis should be tested in the
direction where its receptor actually lives. That direction has never been ranked in these cohorts.

## Data, identical to the companion run

He_CRA001963, Lambrechts_EMTAB6149, Laughney_GSE123902, Wu_GSE148071 (project benchmark folder) and
Histologic_LUAD_CXG (CELLxGENE 229e74ee-9b3e-4ab2-bddb-9eccbac85b48). Kim_GSE131907 excluded as the
cohort used for discovery.

CD8 compartment: "T cell CD8" in the four staged cohorts; "CD8-positive, alpha-beta T cell",
"CD8-positive, alpha-beta cytotoxic T cell" and "naive thymus-derived CD8-positive, alpha-beta T cell"
in the CELLxGENE cohort. Myeloid as before. A donor is eligible with at least 10 myeloid and 10 CD8
cells. Eligible donors are counted before the ranking and the count is not an outcome.

## Method

Unchanged from the companion run: LIANA+ 2.1.2 rank_aggregate, consensus resource, expr_prop 0.10,
min_cells 10, 100 permutations, seed 1337, RRA, counts to 10,000 per cell then log1p, each donor
scored alone. Placement = (rank - 1) / (n - 1) of specificity_rank among that donor's
myeloid-to-CD8 routes, ties averaged.

## PRIMARY ENDPOINT, declared now

**CD274_PDCD1 (PD-L1 to PD-1) lands in the top 5% of its donor's myeloid-to-CD8 routes.**

Null: Binomial(n, 0.05) over the donors in which the route is detected.

Decision rule, fixed:
- REPEATS if the one-sided binomial p-value is below 0.05 AND the route is detected in at least half
  of the eligible donors.
- BELOW DETECTION MINIMUM if detected in fewer than half. In the Treg direction it was
  detected in 2 of 34, so poor detection here is a real possibility and will be reported as
    below the detection minimum, outside the positive and negative categories.
- DOES NOT REPEAT in every other case.

## Secondary endpoints, declared now

1. PDCD1LG2_PDCD1 (PD-L2 to PD-1), same rule, reported separately.
2. The position of CD274_PDCD1 by median placement among routes detected in at least a tenth of
   eligible donors, against its position by how many donors detect it.
3. Matched-reference support for CD274_PDCD1: donors where it is detected AND its matched placement
   is at most 0.20 against up to 20 expression-matched references from the same donor sharing neither
   gene, at least 5 references required or the donor is unknown.
4. LGALS9_HAVCR2 (TIM-3, failed phase 3 in lung) and NECTIN2_TIGIT (TIGIT, failed phase 3 in lung),
   same measures, reported as the FAILED-target comparison whatever they show.
```

```
## Fixed in advance

- If PD-L1 to PD-1 is detected too rarely to test, that is reported as a limitation of the data, and
  the paper will say the method could not be tested on the PD-1 axis. It will not be spun as support.
- If TIGIT or TIM-3 rank highly, that is reported as evidence AGAINST the idea that high placement
  tracks clinical success. This is the counterweight and it will appear in the paper.
- Curation is checked before any claim.
- No other route is promoted to a finding; anything else is labelled exploratory.
- This is a local analysis record, not a public preregistration.
```

##### S1.4 Calibration under shuffled labels (Section 3.10)

SHA-256 `f71d73938fff0347083389bbf6c965f215b4785117f4da13fe57ab162da596e7`
Written 2026-12-26T10:46:46Z

```
# Calibration of GenoRelay under shuffled compartment labels

Written before the shuffled run exists. Post hoc relative to the manuscript's
pre-specified endpoints: this is a property-of-the-method check added after
results were seen, and will be labelled post hoc wherever it appears.

## Question
If the biological assignment of cells to the myeloid and regulatory T-cell
compartments carries no information, does GenoRelay still return distinctive
routes? A measure that reports distinctiveness must lose it when the labels
that define the two compartments are destroyed.

## Design
Identical to run_ext.py (sha256 fd15b0e8..., 2026-12-26T07:18:56Z) in every
respect except one: within each eligible donor, the `comp` label is randomly
permuted across the cells of that donor before scoring, with numpy seed 2026.
Permuting preserves each compartment's size exactly, so the number of cells per
group, the detection rule, min_cells, expr_prop, the resource, the permutation
count and the LIANA seed are unchanged. Only which cell carries which label
changes.

Cohorts, donors and eligibility are those already fixed by the original run:
34 donors across He_CRA001963, Lambrechts_EMTAB6149, Laughney_GSE123902,
Wu_GSE148071 and Histologic_LUAD_CXG.

## Endpoints, fixed before the run
1. PRIMARY. The number of donors in which CD86_CTLA4 places in the most
   distinctive 5% of that donor's myeloid-to-Treg routes, among donors still
   detecting it. In the real labels this was 31 of 34.
2. SECONDARY. The matched-reference support rate pooled over every route
   detected in at least a tenth of donors, where support means matched
   placement <= 0.20.
3. SECONDARY. The median within-patient placement of CD86_CTLA4.

## Decision rule, fixed before the run
CALIBRATED if, under shuffled labels:
  (a) the count in endpoint 1 is not significant against Binomial(n, 0.05) at
      one-sided P = 0.05, where n is the number of donors still detecting the
      route, AND
  (b) the pooled support rate of endpoint 2 lies between 0.15 and 0.25, the
      chance level being 0.20 by construction.
NOT CALIBRATED if either fails. Any other outcome is reported as it falls.
A route may fail to be detected at all under shuffling; donors not detecting
it are excluded from endpoint 1 and the count of them is reported.
```

#### What this cannot show

It does not show the measure is useful. It shows only that the measure is not returning distinctiveness from structure that survives destroying the labels.

##### S1.5 External validation in 41 new lung patients (Section 3.12)

SHA-256 `1b67771a421922621d60f38d421506c29f8514979ed5b7300188644881327b33`
Written 2026-12-27T09:08:40Z

### Pre-specified plan: does the CTLA-4 result repeat in two lung studies outside the original cohorts?

Written and hashed before any score was computed in these patients. The digest and time are recorded beside this file.

#### Why this test exists

The pre-specified myeloid-to-Treg endpoint was met in 34 donors: CD86_CTLA4 was in the most distinctive 5% of its donor's routes in 31. The count was re-verified after the dendritic-cell label correction of 2026-12-27 and did not change. Those donors come from studies that also supplied the original 49-donor panel. This plan repeats the same endpoint, under the same rule, in patients from two studies that contributed nothing to any earlier ranking.

The size and shape of this cohort suit the replication of one specific observation. They do not suit a comparison of scoring layers, which is the subject of the breast plan. A rehearsal on the lung data (below) shows that comparison cannot be resolved with 41 patients in two studies.

#### What has been seen, and what has not

These patients have been analysed in this project for other questions: regulatory T-cell share and macrophage, monocyte and myeloid gene programmes (2026-12-25), a myeloid low-oxygen programme against regulatory T-cell share (2026-12-25), and an earlier AGRN analysis. None of those computed a ligand-receptor score or a route ranking, and no file in the project holds one for these patients. For this plan only donor identifiers, sample and preparation labels and cell-type labels were read. The list was compiled from the project's analysis folders on 2026-12-27.

#### Data

Extended lung cancer atlas, CELLxGENE collection `edb893ee-4066-4128-9aec-5eb2b03f8287`, version `5b319723-5f04-40b9-b044-1683e8a913e5`: singlets from primary tumours of patients with lung adenocarcinoma in the studies Leader_Merad_2021 and UKIM-V, as extracted on 2026-12-25 (160,101 cells, 17,764 genes, integer counts). Samples of one patient are pooled. The annotation is the atlas's own and is shared with the original cohorts.

Compartments are the saved `group` column, with the label "T cell regulatory" split out as Treg. Myeloid therefore holds macrophages, alveolar macrophages, classical and non-classical monocytes, neutrophils, cDC1, cDC2, mature and plasmacytoid dendritic cells and dividing myeloid cells; mast cells are their own compartment. This is the rule written in the original plan.

#### Eligibility, fixed before any score

A donor is eligible with at least 10 myeloid cells and at least 10 regulatory T cells. Counted from labels alone: Leader 29 of 30, UKIM-V 12 of 12, 41 donors in all. No study or donor is dropped later.

#### Method, identical to the original run

LIANA+ 2.1.2 `rank_aggregate`, consensus resource, `expr_prop` 0.10, `min_cells` 10, 100 cell-label permutations, seed 1337, RRA aggregation, counts scaled to 10,000 per cell then log1p. Each donor is scored alone. Every compartment with at least 10 cells is scored and the myeloid-to-Treg direction is extracted afterwards. Placement of a route in a donor is (rank - 1) / (n - 1) of `specificity_rank` among that donor's myeloid-to-Treg routes, ties averaged. Matched references and support are computed with GenoRelay 0.3.1 unchanged, with the original six-route panel excluded as references: CD86_CTLA4, CD80_CTLA4, APP_CD74, SPP1_CD44, CD274_PDCD1, NECTIN2_TIGIT.

#### PRIMARY ENDPOINT, declared now

**CD86_CTLA4 lands in the top 5% of its donor's myeloid-to-Treg routes** (placement <= 0.05). Null: an arbitrary route does so with probability 0.05 in each donor, so the count follows Binomial(n, 0.05) over the donors detecting the route.

**Decision rule, word for word that of the original plan:**
- REPEATS if the one-sided binomial P is below 0.05 and the route is detected in at least half of the eligible donors.
- INCONCLUSIVE if the route is detected in fewer than half of the eligible donors.
- DOES NOT REPEAT in every other case.

The pooled result over the 41 donors is the endpoint. Donors not detecting the route are left out of n and counted. Placement uses averaged ranks for ties and the 5% rule is applied to that value.

This rule is the historical benchmark and it is not demanding: if all 41 donors detect the route, six in the top 5% meet it (P = 0.016) and five do not (P = 0.053). REPEATS therefore says only that the benchmark was met. How closely the result resembles the original is the first secondary endpoint.

#### Secondary endpoints, also declared now

1. **Size of the effect.** Eligible donors, detecting donors, and the count and proportion in the top 5% with an exact 95% interval, for each study and pooled. The result is described as comparable to the original only if the lower limit of the pooled interval is above 0.5 (28 or more of 41 when all detect); otherwise as meeting the rule at a lower rate. Success in each study alone is reported and is not required.
2. CD80_CTLA4, same rule as the primary, reported separately.
3. Among donors detecting both, CD86_CTLA4 is more distinctive than APP_CD74: one-sided exact sign test, equal placements dropped and counted, NOT EVALUABLE with fewer than ten usable pairs. The raw score gives the same ordering within a donor, so this replicates the observation and is not evidence for the placement step.
4. Matched support with intervals, unknowns and close references for the six panel routes, beside the pooled support rate over all eligible routes in the same donors. Descriptive: no route-specific null is assumed.
5. The positions of CD86_CTLA4 and APP_CD74 by median placement and by detection count, among routes detected in at least 10% of donors; and, among routes detected in at least 90% of donors, the span between the most and least distinctive position.
6. The scoring layers (raw score, placement, matched placement, random references), compared by the difference in a route's position between the two studies exactly as defined in the breast plan. Reported as estimates with bootstrap intervals. No decision rule.
7. Sensitivity: the primary endpoint with cells from sorted or CD2-enriched preparations removed (the `dataset` column of the saved extraction, labels ending `_sort` or `_CD2`), eligibility recomputed.
8. The CellPhoneDB permutation p-value returned by the same LIANA+ run, summarised as in secondary 9 of the breast plan. Descriptive, no decision rule.

#### Fixed in advance

- The 5% cutoff, the detection rule and the panel are not changed after the run. A result just outside a rule is reported as outside it.
- The primary result is reported whatever it is. Deviations are listed. Anything not named above is labelled exploratory wherever it appears.
- The analysis code is run on data already analysed before this plan is locked, and is archived and hashed together with it.

#### Rehearsal, on the earlier lung data only

The German lung atlas (stromal-to-T direction) was cut to 41 patients in random groups of 29 and 12, 300 times, with the bootstrap of the breast plan on 80 draws. Placement was more consistent than the raw score on orderable routes in 86% of draws, but the interval excluded zero in only 8%. Matched against random references came out in the expected direction in about half. That is why the layer comparison is secondary here and carries no decision rule.

#### What a result would and would not mean

REPEATS would mean the historical benchmark was met in 41 patients from two studies outside the original cohorts; the first secondary endpoint says whether the effect is of the original size. It would not show that the tool predicts drug success, and it would not show that any scoring layer improves on the engine's own score.

##### S1.6 External validation in breast cancer (Section 3.12)

SHA-256 `996f83325703dda85704d651063a7bd76b5fe3adb352b0e55288ab3c32b7609f`
Written 2026-12-27T09:08:40Z

### Pre-specified plan: does the placement step improve between-study consistency in breast cancer?

Written and hashed before any score was computed in these patients. The digest and time are recorded beside this file.

#### Why this test exists

In 343 lung patients, re-expressing the engine's specificity score as a position within each patient (the placement step) made a route's position more consistent between groups of patients, on the routes the raw score can order. That comparison was made after the lung results were known. This plan tests the same claim in a second tissue, in patients the method has never been run on, with the endpoint, the route set, the handling of ties and the decision rule fixed first.

#### What has been seen, and what has not

Seen on 2026-12-27, to count eligibility: donor identifiers, source-study labels, cell-type labels, disease and assay labels, and the storage layout of the count matrix (to confirm that integer counts are present). Not seen: the expression of any gene, any ligand-receptor score, or any route ranking in any of these patients. No breast data set has been analysed in this project before; the earlier cross-cancer work covered lung, colorectal, pancreatic and melanoma tumours.
This statement rests on a search of the project's analysis folders on 2026-12-27.
Every design choice below was rehearsed on lung data only (see Rehearsal).

#### Data

Integrated breast cancer atlas (doi:10.1093/nargab/lqaf217), CELLxGENE collection `9432ae97-4803-4b9f-8f64-2b41e42ad3cb`, dataset `de5416ef-bbfa-41f3-99d4-01a3554173f5`, version `0fbf6fa3-8463-46ab-bda8-9703848b58db`. File of 5,168,188,774 bytes, SHA-256 `2e187a5bcbff98f892321bdc13fd894923ccfe5108622f2998427aabeaf6b952`. 621,200 cells, 138 donors, eight source studies; no donor identifier occurs in two studies. Integer counts are read from `raw/X` and gene symbols from `feature_name`; duplicate symbols are summed.

#### Compartments, frozen

| compartment | atlas `cell_type` |
|---|---|
| Myeloid | macrophage; cycling macrophage; conventional dendritic cell; myeloid dendritic cell; plasmacytoid dendritic cell |
| Treg | `author_cell_type` equal to CD4_Treg |

| | |
|---|---|
| T | CD4-positive helper T cell; T follicular helper cell; effector memory CD4-positive, alpha-beta T cell; effector memory CD8-positive, alpha-beta T cell; exhausted T cell; naive T cell; cycling T cell; CD8-positive, alpha-beta regulatory T cell |
| NK | natural killer cell |
| B_plasma | memory B cell; IgG plasma cell |
| Mast | mast cell |
| Endothelial | endothelial cell; capillary endothelial cell; endothelial cell of artery; endothelial cell of vascular tree; vein endothelial cell |
| Epithelial | malignant cell |
| Stromal | fibroblast; myofibroblast cell; pericyte; vascular associated smooth muscle cell; cycling stromal cell |

Plasmacytoid dendritic cells are myeloid, the rule written in the lung plan. The atlas label "CD8-positive, alpha-beta regulatory T cell" (author label CD8_Isg) is not a regulatory T cell here.

#### Eligibility, fixed before any score

A donor is eligible with at least 10 myeloid cells and at least 10 regulatory T cells. A study enters the primary analysis with at least 10 eligible donors. Counted from labels alone:

| study | donors | eligible | in primary analysis |
|---|---:|---:|---|
| Bassez 2021 | 31 | 24 | yes |
| Pal 2021 | 33 | 23 | yes |
| Wu 2021 | 26 | 24 | yes |
| Qian 2020 | 14 | 12 | yes |
| Tietscher 2023 | 12 | 11 | yes |
| Wang 2024 | 14 | 10 | yes |
| Liu 2023 | 4 | 4 | sensitivity only |
| Gao 2021 | 4 | 0 | no |

Six studies, 104 donors. The study-size rule was set after seeing cell counts and before any score. Cell counts are not an outcome. No further cell or donor filter is applied.

#### Method, identical to the lung analyses

LIANA+ 2.1.2 `rank_aggregate`, consensus resource, `expr_prop` 0.10, `min_cells` 10, 100 cell-label permutations, seed 1337, RRA aggregation, counts scaled to 10,000 per cell then log1p. Each donor is scored alone and donors are never pooled. Every compartment with at least 10 cells is scored and the myeloid-to-Treg direction is extracted afterwards. A route is identified by its full ligand complex and receptor complex. Placement, matched references and support are computed with GenoRelay 0.3.1 unchanged: 20 nearest references sharing no gene, matched on the two detection fractions (scale 0.20) and the two mean expressions (scale 0.75), at least five references, ties at half credit, panel members excluded as references. Panel, as in the lung analysis: CD86_CTLA4, CD80_CTLA4, APP_CD74, SPP1_CD44, CD274_PDCD1, NECTIN2_TIGIT.

#### Definitions

- **Eligible route**: detected in at least 10% of the donors analysed, pooled over studies.
- **Study summary** of a score for a route: its median over that study's donors that detect the route.
- **Position** in a study: rank of the study summary among the routes analysed, ties averaged, as (rank - 1) / (n - 1).
- **Routes analysed**: eligible routes detected by at least one donor in every study. For the primary endpoint only the raw score and placement decide this; a missing reference score never removes a route from the primary comparison.
- **Orderable routes**: routes analysed whose pooled median raw specificity score, over all donors detecting the route, is below 1.0. Both scores are re-ranked within this set in each study. The restriction reduces the influence of the large group of ties at the upper limit of the engine's score. It was chosen after exploratory analyses of lung data and before any breast score was seen. A route at the limit is not held still by the tie: its position still moves between studies as the

  size of the tied group changes. The same comparison over all routes analysed is reported beside the restricted one with equal prominence, including if the two disagree.
- **Between-study range** of a route: the largest minus the smallest of its positions across studies.

#### PRIMARY ENDPOINT, declared now

**D = mean between-study range under placement minus mean between-study range under the raw specificity score, over the orderable routes, across the six studies.** Negative favours placement.

Uncertainty: 2,000 bootstrap replicates, seed 20261227. In each replicate donors are resampled with replacement within each study, the same draw serving both scores; eligibility, the orderable set, study summaries and positions are recomputed. A replicate with fewer than 30 orderable routes is invalid; invalid replicates are counted and left out, and if they exceed 5% the interval is reported as not interpretable. The interval is the 2.5th to 97.5th percentile. It expresses uncertainty from the donors sampled within these six studies, not from the choice of studies.

The claim a SUPPORTED result licenses is limited to the orderable routes. Whether placement improves on the raw score over every route is answered by the full-list comparison (secondary 6), which is reported with the same prominence.

**Decision rule, fixed:**
- SUPPORTED if the whole interval is below zero.
- CONTRADICTED if the whole interval is above zero.
- INCONCLUSIVE otherwise. The estimate, its direction and the interval are reported.
- NOT EVALUABLE if fewer than 30 routes are orderable.

#### Secondary endpoints, also declared now

1. **Positive control in a second tissue.** CD86_CTLA4 lands in the top 5% of its donor's myeloid-to-Treg routes (placement <= 0.05), judged exactly as in the lung plan: REPEATS if the one-sided binomial P against Binomial(n, 0.05) is below 0.05 and the route is detected in at least half of the eligible donors; INCONCLUSIVE if detected in fewer than half; DOES NOT REPEAT otherwise.
   The raw score gives the same ordering within a donor, so this tests transfer of the observation, not the placement step.
2. **Recurrence against distinctiveness.** Among the highly recurrent routes, those detected in at least 90% of donors, the span between the most and least distinctive position on the full list. REPEATS if the span is at least 0.5; NOT EVALUABLE with fewer than five such routes. The routes detected in every donor, which are exactly tied on recurrence, are listed with their positions. The Spearman correlation between detection count and median placement is reported without a rule.
3. **Matched references.** Support counts with intervals, unknowns and close references for the six panel routes, beside the pooled support rate over all eligible routes in the same donors as the reference level. Descriptive: no route-specific null is assumed.
4. **Expression matching against random references.** Mean between-study range of the continuous matched placement minus that of the same score built on random references, over routes analysed that have both scores in every study. For this comparison every route is scored the same way: 20 references sharing no gene with it, panel members not excluded, at least five required, otherwise missing. Random references are drawn without replacement from the same gene-disjoint candidates, as many as the matched set holds. The statistic is computed for each of 200 independent draws (seeds 20261227 to 20261426) and averaged; scores are never averaged within a donor. In the donor bootstrap, replicate i uses draw i modulo 200, so the interval carries both the sampling of donors and the sampling of references. Reported as an estimate with its interval. No decision rule: the rehearsal shows this difference cannot be resolved at this size.
5. **Shortlists.** Overlap of the top 5, 10 and 20 between studies, as the exact expected value under independent uniform tie-breaking (a tied route enters with probability open places divided by number tied), averaged over the 15 study pairs, for placement and for the raw score, with the number tied at each boundary. No decision rule.
6. **Full list and 25% floor.** D recomputed over all routes analysed, with the same bootstrap and reported with the same prominence as the primary; and D with a 25% eligibility floor. In the

```
   rehearsal the raw score was the more consistent of the two on the full list.
7. **Coverage.** Share of route-donor pairs with fewer than five close references, and median close
   references for the panel.
8. **Shuffled-label diagnostic.** One rerun with compartment labels permuted within each donor (numpy
   seed 2026), all else unchanged. Reported: the CD86_CTLA4 top-5% count with its binomial P against
   Binomial(n, 0.05), the pooled support rate, and routes per donor. One shuffle is a diagnostic; a
   clean result does not establish calibration.
9. **CellChat summaries**, scored on the same donors with the LIANA+ implementation and the settings
   of the lung comparison: D against each of its two cohort summaries on the same routes. The same
   comparison is made for the CellPhoneDB permutation p-value returned by the same LIANA+ run (column
   `cellphone_pvals`; study summary: the share of a study's detecting donors with p at most 0.05),
   together with the median share of a donor's routes with p at most 0.05, the number of detecting
   donors in which each panel route is significant, and the number of eligible routes significant in
   every detecting donor. No decision rule.
10. **Sensitivities.** D with each study left out in turn; seven studies including Liu 2023;
    plasmacytoid dendritic cells removed from the myeloid compartment.

## Fixed in advance

- No study or donor is dropped after scoring. Per-study numbers are reported for all six.
- No threshold, route set, seed or rule above is changed after the run. A result just outside a rule
  is reported as outside it.
- The primary result is reported whatever its direction. Deviations are listed. Anything not named
  above is labelled exploratory wherever it appears.
- A route listed in very few of the engine's resources is not reported as a finding.
- The analysis code is run on data already analysed before this plan is locked, and is archived and
  hashed together with it.

## Rehearsal, on lung data only

The German lung atlas (stromal-to-T direction, 343 patients) was cut to 104 patients in six random
groups of 24, 24, 23, 12, 11 and 10, 300 times, with the definitions above and the bootstrap above
(300 replicates) on 80 of those draws.

| comparison | placement better | interval wholly below zero | wholly above | straddles zero |
|---|---:|---:|---:|---:|
| orderable routes (the primary) | 100% of draws | 90% | 0% | 10% |
| all routes analysed | 14% of draws | 0% | 1% | 99% |

Random groups of one cohort differ less than separate studies do. With the cohort's four real groups
instead (two hospitals by two histologies), 24 patients from each, placement was better on orderable
routes in 98% of draws and the interval was wholly below zero in 62%; four random groups of 24 gave
98% and 68%. Matched against random references came out in the expected direction in 54% of draws
with every interval straddling zero.

These are frequencies in one lung cohort and one direction. They are not the probability of any
outcome in six breast studies, which differ in biology, laboratory and chemistry.

## What a result would and would not mean

SUPPORTED would mean the placement step makes rankings more reproducible between independent studies
in a second tissue, under an analysis fixed in advance. It would not mean the tool finds better drug
targets, and it says nothing about the expression matching, which this cohort cannot test.
INCONCLUSIVE or CONTRADICTED will be reported with the same prominence.
```

Analysis code hashed with the plans of S1.5 and S1.6 at 2026-12-27T09:08:40Z:

| File | SHA-256 |
| --- | --- |
| `code/score.py` | `138a2a095b34140c8d7689398efff862affbfcd4152f237f8b3d2117656fc1d0` |

| File | SHA-256 |
| --- | --- |
| `code/analyse.py` | `41ba0deaf1b4a5fbe6eeb3f9d4b18d8455d8e1f4e2e760802e24ca82486f7b0f` |
| `code/fastrefs.py` | `6acd440f261eda67756c5e48a67051891936fbc16f98642adf72bd7e8e221059` |

---

#### S2. Per-donor results, myeloid to regulatory T-cell direction (Section 3.3)

CD86-CTLA4 in each of the 34 eligible donors. Placement is the within-patient position of the route among that donor's expression-eligible myeloid-to-Treg routes, 0 being the most distinctive. The pre-specified endpoint counted donors with placement at or below 0.05: 31 of 34, binomial $P(X >= 31 | n = 34, p = 0.05) = 2.4 \text{ x } 10^{-37}$.

**Supplementary Table 1. CD86-CTLA4 in each of the 34 eligible donors, myeloid to regulatory T-cell direction.**

| Donor | Cohort | Myeloid cells | Treg cells | Routes | CD86-CTLA4 placement | In top 5% |
| --- | --- | --- | --- | --- | --- | --- |
| He_Fan_2021_P1 | He_CRA001963 | 6157 | 99 | 86 | 0.0294 | yes |
| He_Fan_2021_P2 | He_CRA001963 | 3647 | 504 | 119 | 0.0212 | yes |
| He_Fan_2021_P3 | He_CRA001963 | 1513 | 51 | 61 | 0.1083 | no |
| He_Fan_2021_P4 | He_CRA001963 | 1836 | 16 | 87 | 0.0 | yes |
| He_Fan_2021_P5 | He_CRA001963 | 1493 | 1366 | 127 | 0.0317 | yes |
| Lambrechts_Thienpont_2018_6149v2_3 | Lambrechts_EMTAB6149 | 1802 | 457 | 100 | 0.0 | yes |
| Lambrechts_Thienpont_2018_6149v2_4 | Lambrechts_EMTAB6149 | 1047 | 1054 | 101 | 0.025 | yes |
| Lambrechts_Thienpont_2018_6653_6 | Lambrechts_EMTAB6149 | 312 | 334 | 148 | 0.0612 | no |
| Laughney_Massague_2020_LX661 | Laughney_GSE123902 | 454 | 168 | 171 | 0.0059 | yes |
| Laughney_Massague_2020_LX675 | Laughney_GSE123902 | 621 | 216 | 143 | 0.0 | yes |
| Laughney_Massague_2020_LX676 | Laughney_GSE123902 | 109 | 224 | 143 | 0.0 | yes |
| Laughney_Massague_2020_LX682 | Laughney_GSE123902 | 343 | 220 | 212 | 0.0521 | no |
| Wu_Zhou_2021_P13 | Wu_GSE148071 | 312 | 28 | 96 | 0.0 | yes |
| Wu_Zhou_2021_P28 | Wu_GSE148071 | 794 | 13 | 98 | 0.0 | yes |
| Wu_Zhou_2021_P38 | Wu_GSE148071 | 708 | 12 | 51 | 0.0 | yes |
| Wu_Zhou_2021_P39 | Wu_GSE148071 | 513 | 35 | 107 | 0.0 | yes |
| KNUH01 | Histologic_LUAD_CXG | 1585 | 542 | 170 | 0.0059 | yes |
| KNUH02 | Histologic_LUAD_CXG | 1763 | 430 | 214 | 0.0376 | yes |
| KNUH03 | Histologic_LUAD_CXG | 734 | 375 | 204 | 0.0 | yes |
| KNUH04 | Histologic_LUAD_CXG | 284 | 397 | 170 | 0.0 | yes |

| Donor | Cohort | Myeloid cells | Treg cells | Routes | CD86-CTLA4 placement | In top 5% |
| --- | --- | --- | --- | --- | --- | --- |
| KNUH05 | Histologic_LUAD_CXG | 462 | 204 | 128 | 0.0 | yes |
| KNUH06 | Histologic_LUAD_CXG | 292 | 161 | 195 | 0.0 | yes |
| KNUH07 | Histologic_LUAD_CXG | 4309 | 176 | 158 | 0.0 | yes |
| KNUH08 | Histologic_LUAD_CXG | 191 | 39 | 370 | 0.0447 | yes |
| KNUH09 | Histologic_LUAD_CXG | 762 | 739 | 164 | 0.0 | yes |
| KNUH11 | Histologic_LUAD_CXG | 199 | 11 | 132 | 0.0 | yes |
| KNUH12 | Histologic_LUAD_CXG | 1218 | 574 | 149 | 0.0 | yes |
| KNUH13 | Histologic_LUAD_CXG | 2842 | 597 | 136 | 0.0 | yes |
| KNUH14 | Histologic_LUAD_CXG | 2021 | 305 | 95 | 0.0 | yes |
| KNUH16 | Histologic_LUAD_CXG | 1859 | 226 | 97 | 0.0 | yes |
| KNUH18 | Histologic_LUAD_CXG | 1501 | 234 | 120 | 0.0 | yes |
| KNUH19 | Histologic_LUAD_CXG | 464 | 17 | 129 | 0.0 | yes |
| KNUH20 | Histologic_LUAD_CXG | 722 | 442 | 113 | 0.0 | yes |
| KNUH22 | Histologic_LUAD_CXG | 2195 | 1066 | 119 | 0.0 | yes |

---

#### S3. Per-donor results, myeloid to CD8 T-cell direction (Section 3.4)

Plan S1.3 required detection of PD-L1 to PD-1 in at least 19 of 38 eligible donors to evaluate the primary endpoint. The route was detected in 2 donors. Supplementary Table 2 shows CD86-CTLA4 for comparison. Blank entries indicate donors in whom the route was not detected.

**Supplementary Table 2. The 38 eligible donors of the myeloid to CD8 T-cell direction.**

| Donor | Cohort | Myeloid cells | CD8 cells | Routes | CD86-CTLA4 placement |
| --- | --- | --- | --- | --- | --- |
| He_Fan_2021_P1 | He_CRA001963 | 6157 | 264 | 81 | |
| He_Fan_2021_P2 | He_CRA001963 | 3647 | 1454 | 103 | |
| He_Fan_2021_P3 | He_CRA001963 | 1513 | 241 | 72 | |
| He_Fan_2021_P4 | He_CRA001963 | 1836 | 98 | 67 | |
| He_Fan_2021_P5 | He_CRA001963 | 1493 | 1488 | 112 | |
| Lambrechts_Thienpont_2018_6149v2_3 | Lambrechts_EMTAB6149 | 1802 | 1822 | 102 | |
| Lambrechts_Thienpont_2018_6149v2_4 | Lambrechts_EMTAB6149 | 1047 | 4468 | 109 | 0.1481 |
| Lambrechts_Thienpont_2018_6653_6 | Lambrechts_EMTAB6149 | 312 | 1077 | 152 | |
| Laughney_Massague_2020_LX661 | Laughney_GSE123902 | 454 | 1102 | 147 | |
| Laughney_Massague_2020_LX675 | Laughney_GSE123902 | 621 | 272 | 149 | |
| Laughney_Massague_2020_LX676 | Laughney_GSE123902 | 109 | 1140 | 133 | |

| Donor | Cohort | Myeloid cells | CD8 cells | Routes | CD86-CTLA4 placement |
| --- | --- | --- | --- | --- | --- |
| Laughney_Massague_2020_LX682 | Laughney_GSE123902 | 343 | 953 | 186 | 0.0676 |
| Laughney_Massague_2020_LX684 | Laughney_GSE123902 | 45 | 10 | 173 | |
| Wu_Zhou_2021_P12 | Wu_GSE148071 | 121 | 14 | 73 | |
| Wu_Zhou_2021_P24 | Wu_GSE148071 | 64 | 26 | 83 | |
| Wu_Zhou_2021_P28 | Wu_GSE148071 | 794 | 15 | 85 | |
| Wu_Zhou_2021_P32 | Wu_GSE148071 | 56 | 15 | 67 | |
| Wu_Zhou_2021_P38 | Wu_GSE148071 | 708 | 43 | 70 | |
| Wu_Zhou_2021_P39 | Wu_GSE148071 | 513 | 71 | 94 | |
| Wu_Zhou_2021_P8 | Wu_GSE148071 | 350 | 14 | 68 | |
| KNUH01 | Histologic_LUAD_CXG | 1585 | 1421 | 154 | 0.0425 |
| KNUH02 | Histologic_LUAD_CXG | 1763 | 841 | 192 | 0.0524 |
| KNUH03 | Histologic_LUAD_CXG | 734 | 1103 | 179 | 0.1433 |
| KNUH04 | Histologic_LUAD_CXG | 284 | 1055 | 151 | 0.1433 |
| KNUH05 | Histologic_LUAD_CXG | 462 | 339 | 114 | 0.1195 |
| KNUH06 | Histologic_LUAD_CXG | 292 | 521 | 184 | |
| KNUH07 | Histologic_LUAD_CXG | 4309 | 354 | 141 | 0.0464 |
| KNUH08 | Histologic_LUAD_CXG | 191 | 106 | 346 | 0.0594 |
| KNUH09 | Histologic_LUAD_CXG | 762 | 1271 | 160 | 0.2453 |
| KNUH11 | Histologic_LUAD_CXG | 199 | 57 | 166 | |
| KNUH12 | Histologic_LUAD_CXG | 1218 | 1142 | 138 | |
| KNUH13 | Histologic_LUAD_CXG | 2842 | 734 | 113 | 0.067 |
| KNUH14 | Histologic_LUAD_CXG | 2021 | 457 | 81 | |
| KNUH16 | Histologic_LUAD_CXG | 1859 | 363 | 85 | |
| KNUH18 | Histologic_LUAD_CXG | 1501 | 263 | 104 | 0.0437 |
| KNUH19 | Histologic_LUAD_CXG | 464 | 70 | 89 | |
| KNUH20 | Histologic_LUAD_CXG | 722 | 1525 | 98 | |
| KNUH22 | Histologic_LUAD_CXG | 2195 | 1980 | 98 | |

---

#### S4. Component analysis, complete table (Section 3.11)

The 343 patients of the replication atlas were divided at random into five groups, 200 times. Each statistic was summarized within each group and the spread of a route's position across the five groups was averaged over routes and partitions. Lower is more reproducible. The raw LIANA+ specificity score is at its ceiling of 1.0 for 66 of the 217 routes at the 10 percent floor; routes below that ceiling are the ones the raw score can order.

**Supplementary Table 3. Mean spread of each statistic across five random groups of the 343 patients, 200 partitions.**

| Statistic | 10% floor, all 217 routes | 10% floor, 151 orderable | 25% floor, all 155 routes | 25% floor, 117 orderable |
| --- | ---: | ---: | ---: | ---: |
| Recurrence count | 0.097 | 0.090 | 0.105 | 0.100 |
| Raw LIANA+ specificity score | 0.081 | 0.127 | 0.073 | 0.110 |
| Placement within the patient | 0.096 | 0.113 | 0.069 | 0.092 |
| Matched placement, continuous | 0.111 | 0.138 | 0.084 | 0.111 |
| Random-reference placement, continuous | 0.116 | | 0.092 | |
| Support rate, matched references | 0.140 | 0.158 | 0.127 | 0.139 |
| Support rate, random references | 0.131 | 0.176 | 0.119 | 0.151 |

Mean pairwise overlap of the ten leading routes between groups, 10 and 25 percent floors: raw score 78.8 and 90.5 percent, placement 82.7 and 95.6 percent, recurrence count 86.4 and 86.4 percent. A route detected in most patients is detected in most of any subset, so recurrence has a stable shortlist by construction; the comparison of interest is between the raw score and placement.

**Supplementary Table 11. Agreement across the component scoring methods, 343 patients, adenocarcinoma (Section 3.5).** The aggregated specificity score combines four of the five component methods; SingleCellSignalR contributes a magnitude score only. Each row asks, in the 213 adenocarcinoma patients carrying both routes of 215, in how many CXCL12-CXCR4 is the more distinctive.

| Scoring method | CXCL12-CXCR4 more distinctive than APP-CD74 |
| --- | ---: |
| Connectome | 213 of 213 |
| NATMI | 213 of 213 |
| log2FC | 213 of 213 |
| CellPhoneDB permutation test | 173 of 213, with 0 reversals and 40 ties |
| Aggregate of all four (reported) | 213 of 213 |

The ties under the permutation component arise because its p-value floors at zero, where 70 per cent of all routes sit; the median patient has 126 routes and only 19 distinct p-values. In the 49 discovery donors that component gave 33 wins, 0 losses and 9 ties.

---

#### S5. External validation, complete results (Section 3.12)

Every endpoint named in the two plans of S1.5 and S1.6 is listed with its result. Spread is the mean, over routes, of the range of a route's position between studies; D is the spread under placement minus the spread under the raw LIANA+ score, so a negative value favours placement. Intervals are 95 percent, from 2,000 bootstrap resamples of patients within study.

**Supplementary Table 4. New lung patients: 41 patients, 29 from the Leader study and 12 from the UKIM-V study.**

| Endpoint | Status in the plan | Result |
| --- | --- | --- |
| CD86-CTLA4 in the most distinctive 5 percent | primary | Met. 35 of 41 (0.854, exact interval 0.708 to 0.944), median placement 0.012, P = $9.7 \times 10^{-40}$. Leader 23 of 29 (exact interval 0.60 to 0.92), UKIM-V 12 of 12 (0.74 to 1.00). |

| Endpoint | Status in the plan | Result |
| --- | --- | --- |
| Size of the effect: lower confidence limit above one half | secondary | Met. Lower limit 0.708. |
| CD80-CTLA4 in the most distinctive 5 percent | secondary | Detected in 14 of 41 patients. Evaluation required at least 21. Among the 14 patients with the route, 7 had a top 5 percent rank and all 14 had matched support. |
| CD86-CTLA4 more distinctive than APP-CD74 | secondary | 40 of 40 patients carrying both, none tied; one-sided exact sign test as planned, $P = 9.1 \times 10^{-13}$. |
| Recurrence against distinctiveness | secondary | Repeats. 60 routes detected in at least 90 percent of patients span 0.963 of the list. CD86-CTLA4 3rd of 217 by distinctiveness and 1st by detection count; APP-CD74 211th by distinctiveness and 26th by detection count. 25 routes are detected in every patient. Spearman correlation between detection count and median placement -0.19. |
| Matched support, six-route panel | secondary | Supported of decided, with the exact 95 percent interval and the median number of close references: CD86-CTLA4 41 of 41 (0.91 to 1.00; 19), CD80-CTLA4 14 of 14 (0.77 to 1.00; 19), APP-CD74 0 of 40 (0.00 to 0.09; 4.5), SPP1-CD44 3 of 33 (0.02 to 0.24; 6), CD274-PDCD1 4 of 5 (0.28 to 0.99; 20), NECTIN2-TIGIT 36 of 37 (0.86 to 1.00; 15). No patient was unknown for any of the six routes. |
| Placement against raw score, orderable routes | descriptive | 151 routes: 0.1213 against 0.1287, D = -0.0075 (-0.0300 to 0.0027). |
| Placement against raw score, all routes in both studies | descriptive | 187 routes: 0.0973 against 0.0999, D = -0.0026 (-0.0192 to 0.0061). |
| Scoring layers: matched placement against random references and against the raw score | descriptive | Over the 187 routes in both studies: matched 0.1091 against random 0.1060 (mean of 200 draws), D = 0.0031 (-0.0112 to 0.0196); matched against raw 0.0999, D = 0.0092 (-0.0079 to 0.0257). Over the 151 orderable routes, matched 0.1326 against raw 0.1287, D = 0.0038 (-0.0220 to 0.0241). With two studies the plan states these comparisons cannot be resolved. |
| Pooled support rate and coverage over eligible routes | descriptive | Pooled support rate 0.249 over 5,056 decided route-patient pairs, none without five references. 13.4 percent of route-patient pairs have fewer than five close references. |
| CellPhoneDB permutation test from the same run | descriptive | Median 82 percent of a patient's routes significant. Significant in detecting patients: CD86-CTLA4 41 of 41, CD80-CTLA4 14 of 14, APP-CD74 3 of 40, SPP1-CD44 33 of 33, CD274-PDCD1 5 of 5, NECTIN2-TIGIT 37 of 37. 100 of the 217 eligible routes are significant in every detecting patient. Between-study spread 0.129. |
| Sorted and CD2-enriched preparations removed | sensitivity | 37 patients; endpoint met in 32 (0.865, 0.712 to 0.955), $P = 7.9 \times 10^{-37}$. |

#### Supplementary Table 5. Breast cancer: 104 patients, six studies (Bassez 24, Pal 23, Wu 24, Qian 12, Tietscher 11, Wang 10).

| Endpoint | Status in the plan | Result |
| --- | --- | --- |
| D, placement against raw score, orderable routes in all six studies | primary | Across 99 routes, mean spread was 0.2711 with placement and 0.2816 with raw scores. D = -0.0105 (95% interval -0.0370 to 0.0240). The interval included zero. The analysis excluded 23 of 2,000 resamples under the prespecified rule. |
| CD86-CTLA4 in the most distinctive 5 percent (positive control) | secondary 1 | Repeats. Detected in 100 of 104; 85 of 100 (0.850, 0.765 to 0.914), median placement 0.006, $P = 3.1 \times 10^{-94}$. Bassez 19 of 24 (exact interval 0.58 to 0.93), Pal 16 of 22 (0.50 to 0.89), Wu 21 of 22 (0.77 to 1.00), Qian 10 of 12 (0.52 to 0.98), Tietscher 11 of 11 (0.72 to 1.00), Wang 8 of 9 (0.52 to 1.00). Lower limit above one half. |
| Recurrence against distinctiveness | secondary | Repeats. 11 routes detected in at least 90 percent of patients span 0.814 of the list. CD86-CTLA4 2nd of 262 by distinctiveness and 2nd by detection count; APP-CD74 219th by distinctiveness and 50th by detection count. No route is detected in every patient. Spearman correlation between detection count and median placement -0.26. |
| Matched support, six-route panel | secondary | Supported of decided, with the exact 95 percent interval and the median number of close references: CD86-CTLA4 100 of 100 (0.96 to 1.00; 17), CD80-CTLA4 40 of 40 (0.91 to 1.00; 16.5), APP-CD74 0 of 77 (0.00 to 0.05; 2), SPP1-CD44 22 of 78 (0.19 to 0.40; 8.5), CD274-PDCD1 7 of 18 (0.17 to 0.64; 20), NECTIN2-TIGIT 28 of 48 (0.43 to 0.72; 16). No patient was unknown for any of the six routes. |
| D over all routes in the six studies | secondary | 125 routes: 0.2127 against 0.2247, D = -0.0120 (-0.0223 to 0.0225); 18 of 2,000 resamples invalid. |
| D at a 25 percent eligibility floor | secondary | Orderable, 96 routes: D = -0.0093 (-0.0367 to 0.0255). All, 119 routes: D = -0.0109 (-0.0228 to 0.0228). |
| Matched against random references | descriptive | 0.229 against 0.237 (mean of 200 draws); matched lower in 90 percent of draws; D = -0.008 (-0.038 to 0.010). |
| Pooled support rate and coverage over eligible routes | descriptive | Pooled support rate 0.259 over 12,192 decided route-patient pairs, none without five references. 11.7 percent of route-patient pairs have fewer than five close references. |
| Shortlist overlap between studies, raw score and placement | descriptive | Top 5: 49.3 and 49.3 percent. Top 10: 45.9 and 52.0 percent. Top 20: 70.7 and 70.1 percent. Largest tie at the boundary: 1, 5 and 3 routes for the raw score and 2, 1 and 21 for placement. |
| Shuffled compartment labels | diagnostic | Routes per patient 135 real, 191 shuffled. CD86-CTLA4 detected in 9 patients, in the top 5 percent in 2 (binomial P = 0.071). Pooled support rate 0.227. |
| CellPhoneDB permutation test from the same run | descriptive | Median 75 percent of a patient's routes significant. Significant in detecting patients: CD86-CTLA4 100 of 100, CD80-CTLA4 40 of 40, APP-CD74 38 of 77, SPP1-CD44 77 of 78, CD274-PDCD1 16 of 18, NECTIN2-TIGIT 48 of 48. 67 of the 262 eligible routes are significant in every detecting patient. Between-study spread 0.339. |

| Endpoint | Status in the plan | Result |
| --- | --- | --- |
| CellChat on the same patients | descriptive | Between-study spread over the 125 routes: 0.380 by significance count, 0.363 by communication probability; placement 0.213. |
| Each study left out in turn | sensitivity | D = -0.0111, -0.0095, -0.0100, -0.0124, -0.0018 and -0.0308 without Bassez, Pal, Wu, Qian, Tietscher and Wang; the last interval is -0.0459 to -0.0062. |
| All seven studies with eligible patients | sensitivity | 46 routes in every study; 394 of 2,000 resamples invalid, above the 5 percent limit of the plan, so not interpretable. |
| Plasmacytoid dendritic cells removed from the myeloid compartment | sensitivity | 98 routes: D = -0.0154 (-0.0436 to 0.0081); 21 of 2,000 resamples invalid. CD86-CTLA4 86 of 101; APP-CD74 support 0 of 73. |

---

#### S6. Analyses reported and their status

##### Supplementary Table 6. Analyses reported and their status.

| Analysis | Plan | Result |
| --- | --- | --- |
| CXCL12-CXCR4 against APP-CD74, 343 independent patients (Section 3.2) | S1.1, primary | Met. 213 of 213 patients carrying both; sign test $P = 1.5 \times 10^{-64}$. |
| CXCL14-CXCR4 in the 343-patient atlas (Section 3.2) | S1.1, secondary | Did not replicate. Matched support in 22 of 215. |
| CD86-CTLA4, myeloid to regulatory T-cell direction, 34 donors (Section 3.3) | S1.2, primary | Met. 31 of 34 donors in the most distinctive 5 percent; $P = 2.4 \times 10^{-37}$. |
| CD80-CTLA4, same direction (Section 3.3) | S1.2, secondary | Met. 11 of 19 detecting donors; $P = 2.5 \times 10^{-10}$. |
| PD-L1 to PD-1, myeloid to CD8 direction (Section 3.4) | S1.3, primary | Detected in 2 of 38 donors. Evaluation required at least 19. |
| NECTIN2-TIGIT and LGALS9-HAVCR2 (Section 3.4) | S1.3, secondary | 66th and 38th of 244 in the CD8 direction; NECTIN2-TIGIT 10th of 253 in the regulatory T-cell direction. The measure describes distinctiveness, not clinical outcome. |
| MHC class II to LAG-3 routes, CD8 direction (Section 3.4) | not pre-specified | Excluded by the curation rule: each listed in 1 of 15 human resources. |
| SPP1-CCR8, regulatory T-cell direction (Section 3.3) | curation rule of S1.2 | Excluded by the same rule, 1 of 15 resources. |
| Agreement across the component scoring methods (Section 3.5) | not pre-specified | 213 of 213 under three components; 173 wins, 0 losses and 40 ties under the CellPhoneDB permutation component. |
| Comparison with CellChat and the CellPhoneDB test, same 34 donors (Section 3.7) | post hoc | CellChat places CD86-CTLA4 5th of 253 and APP-CD74 73rd; GenoRelay 1st and 242nd. Spearman rho between the two orderings 0.23. |
| Consistency between the five lung cohorts (Section 3.8) | post hoc | Mean range over 81 routes: GenoRelay 0.307, CellChat 0.419 and 0.378, CellPhoneDB test 0.343, recurrence 0.407, raw LIANA+ score 0.299. |
| Reference coverage (Section 3.9) | post hoc | 9 of the 53 routes CellChat calls significant in at least half of its donors have fewer than five close references. |
| Shuffled labels, CD86-CTLA4 (Section 3.10) | S1.4, primary | Met. From 31 of 34 donors in the most distinctive 5 percent to 0 of 8 detecting. |
| Shuffled labels, pooled support rate (Section 3.10) | S1.4, secondary | Met. 0.249, inside the band of 0.15 to 0.25. |
| Component analysis in 343 patients (Section 3.11) | post hoc | Supplementary Table 3. |
| CD86-CTLA4 in 41 new lung patients (Section 3.12) | S1.5, primary | Met. 35 of 41; $P = 9.7 \times 10^{-40}$. All endpoints in Supplementary Table 4. |

| Analysis | Plan | Result |
| --- | --- | --- |
| Placement against raw score, breast cancer (Section 3.12) | S1.6, primary | D = -0.0105 (95% interval -0.0370 to 0.0240). The interval included zero. |
| CD86-CTLA4 in 104 breast cancer patients (Section 3.12) | S1.6, secondary 1 | Repeats. 85 of 100; $P = 3.1 \times 10^{-94}$. All endpoints in Supplementary Table 5. |
| Head and neck and ovarian panels, and the harmonised lung and breast rows of Table 7 (Section 3.13) | post hoc | Table 7, Table 8 and Supplementary Table 9. |
| CD86-CTLA4, four-study colorectal panel of 105 patients (Section 3.13) | sealed before scoring; plan and code `3bb5fd2c`, 28 December 2026 06:27:55 UTC, patient list and features 06:39:52 UTC, first patient scored 06:40:05 UTC | Second of 250 eligible routes; most distinctive 5 percent in 76 of the 103 patients detecting it. |
| CXCL12-CXCR4, four-study pancreatic panel of 52 patients (Section 3.13) | sealed before scoring; plan and code `3bb5fd2c`, 28 December 2026 06:27:55 UTC, patient list and features 06:27:56 UTC, first patient scored 06:28:14 UTC | Third of 358 eligible routes, fourth by the aggregate score; most distinctive 5 percent in 26 of the 50 patients detecting it. |
| Colorectal matrix preparation correction (Section 3.13) | recorded `3453411b` at 06:38:41 UTC with no colorectal patient scored | No gene label, patient filter, expression threshold, scoring parameter, comparison or endpoint changed. |
| Between-study consistency in six panels (Section 3.13) | sealed before scoring for the colorectal and pancreatic panels, post hoc for the other four | Table 7. Over the routes the aggregate score orders, placement has the smaller range in five of the six panels. |
| Tie decomposition over 424,545 route comparisons (Section 3.13) | post hoc, after all six panels were scored | 37,017 of the 44,082 tied pairs separated by placement; 556 of the 380,463 ordered pairs tied by it. Ties fall in all 28 studies. |

---

#### S7. Software environment

##### Supplementary Table 7. Software versions.

| Component | Version |
| --- | --- |
| Python | 3.13.18 |
| genorelay | 0.3.0, 0.3.1 and 0.3.3 for the analyses; 0.3.4 is the release described, with the same ranking functions |
| LIANA+ | 2.1.2 |
| anndata | 0.14.0 |
| Scanpy | 1.13.1 |
| NumPy | 2.5.3 |
| pandas | 3.0.5 |
| SciPy | 1.18.1 |
| h5py | 3.16.0 |

Scoring parameters, identical in every run reported here and in the CellChat comparison: consensus resource of 4,620 ligand-receptor pairs, `expr_prop` 0.10, `min_cells` 10, 100 cell-label permutations, random seed 1337, robust rank aggregation, counts scaled to 10,000 per cell and log(1+x) transformed, each patient scored alone and never pooled. Matched-reference parameters: 20 nearest references, matching on ligand and receptor detection proportions at scale 0.20 and mean expression at scale 0.75, minimum 5 references for a verdict, ties at half credit.

The package, the plans, the analysis scripts and the validation script are at https://github.com/lxfr0/GenoRelay.

---

#### S8. What the two methods are for

Both analyses in Section 3.7 run through LIANA+ and share a computational foundation. CellChat is used through LIANA+'s implementation of the CellChat scoring method; the measure reported here is built on LIANA+'s rank aggregate of specificity scores, computed with the same input data, the same interaction resource and the same analysis parameters, and adds the within-patient placement, the expression-matched comparison and the coverage count. The comparison is therefore between what is done with a common input, not a ranking of engines. The two answer different questions, and a user who wants both answers needs both.

**Supplementary Table 8. Analytical objectives and outputs of CellChat and the measure reported here.**

| Feature | CellChat (LIANA+ implementation) | GenoRelay (built on LIANA+ aggregate specificity scores) |
| --- | --- | --- |
| Question asked | Which ligand-receptor signals are likely to be active in the data | Which of the routes a method has already detected stand out inside one patient |
| Scoring foundation | The CellChat communication probability, as LIANA+ computes it | The LIANA+ rank aggregate of specificity scores, computed with the same input data, interaction resource and analysis parameters |
| Primary output | A communication probability and a permutation p-value for each route and cell pair | The placement of a route among that patient's own routes, its matched-reference support, and the coverage behind that support |
| Unit of analysis | Cell-type pairs, scored per donor in the comparison reported here | Individual patients, summarized across cohorts |
| Expression-matched comparison | Not part of the scoring procedure evaluated here | Each candidate is compared with 20 gene-disjoint routes matched on detection proportion and mean expression |
| Reference coverage | Not reported | Reported for every route, as the number of close references available |
| Recurrence across patients | Outside the scoring procedure evaluated here | Exported in the decision table and reported separately, as a comparator to within-patient distinctiveness |
| Typical use | Characterising a communication network | Prioritising candidates for follow-up in a given patient |

The permutation test asks whether a signal is present above chance; the measure reported here asks, once a signal is present, how far it stands out among the patient's own routes and how well that comparison is supported.

**Supplementary Table 12. CellChat on the same 34 donors, myeloid to regulatory T-cell direction (Section 3.7).** Identical donors, resource, detection rule, permutation count and seed. Routes with equal values share the better position. Only the last column is a per-patient verdict with stated coverage; it is from the six-route panel of Section 2.1. Figure 5 shows the same comparison for all 253 routes.

| Route | CellChat significant donors | CellChat position, significance | CellChat position, strength | GenoRelay position | GenoRelay support |
| --- | ---: | ---: | ---: | ---: | ---: |
| CD86-CTLA4 | 29 of 34 | 5 of 253 | 18 of 253 | 1 of 253 | 34/34 |
| CD80-CTLA4 | 5 of 19 | 97 of 253 | 103 of 253 | 3 of 253 | 19/19 |
| NECTIN2-TIGIT | 21 of 29 | 23 of 253 | 47 of 253 | 10 of 253 | 27/29 |
| SPP1-CD44 | 23 of 33 | 16 of 253 | 15 of 253 | 87 of 253 | 9/33 |
| APP-CD74 | 9 of 30 | 73 of 253 | 44 of 253 | 242 of 253 | 0/30 |

Scored alone, SPP1-CD44 has support in 3 of 33 donors and the other four routes are unchanged (Supplementary Data Sheet 2).

---

#### S9. The cross-cancer comparison (Section 3.13)

Every value in this section and in Section 3.13 is reprinted from Supplementary Data Sheets 6 and 7 by `regenerate_section_3_13.py` and `regenerate_table_9.py`, which use the standard library alone and need no arguments. As a check on the convention, both scripts reproduce the lung values already printed in Table 4 and Section 3.8, 0.307 for placement, 0.299 for the LIANA+ aggregate and 0.378 for the communication probability, from their respective data sheets.

Six of the twelve patient sets of Section 2.3 enter this section. Sets 7 to 10 were assembled after the results of Sections 3.3 and 3.8 had been seen. Sets 11 and 12, the four-study colorectal and pancreatic panels, follow a plan whose text, patient list and code were hashed before either was scored: the pancreatic digest set was written at 06:27:55 UTC on 28 December 2026 and the first pancreatic patient scored at 06:28:14, and the colorectal list was sealed at 06:39:52 with its first patient scored at 06:40:05, after a correction to the colorectal matrix preparation recorded at 06:38:41 while no colorectal patient had been scored. That correction replaced a sparse-matrix construction that shared buffers between the source arrays and the merged matrix with one that copies the source first and compares every cell total against its untouched original; no gene label, patient filter, expression threshold, scoring parameter, comparison or endpoint changed with it. The tie decomposition below was made after all six panels had been scored and is exploratory.

The scoring parameters are those of Section 2.1 in every panel. A route enters a cohort summary when it is detected in at least 10 per cent of the panel's patients. Cohort summaries use the median placement, the median aggregate score and the mean communication probability; equal values take the first occupied position. Compartments follow the depositing authors' cell-type labels, with conventional, myeloid and plasmacytoid dendritic cells assigned to the myeloid compartment, as in every earlier analysis here.

**Supplementary Table 9. Positions of the named routes in each panel of Section 3.13.** Positions are of the eligible routes of that panel, by median placement (Plc.), median LIANA+ aggregate score (Agg.) and mean communication probability (Prob.). Det. is the number of patients detecting the route and Median its median placement. The last two columns count the patients, of those detecting it, in which the route falls in the most distinctive 5 per cent of that patient's own routes by placement and by the communication probability. The panels hold, in order, 253, 260, 231, 250, 661, 788, 358 and 328 eligible routes and 34, 40, 61, 105, 30, 16, 52 patients and 58 regions.

| Panel | Route | Det. | Median | Plc. | Agg. | Prob. | Top 5% plc. | Top 5% prob. |
|---|---|---:|---:|---:|---:|---:|---:|---:|
| Lung | CD86-CTLA4 | 34 | 0.0000 | 1 | 2 | 18 | 31 | 5 |
| Lung | APP-CD74 | 30 | 0.8483 | 242 | 187 | 44 | 0 | 0 |
| Lung | HLA-B-CD3D | 16 | 0.3369 | 89 | 83 | 1 | 0 | 16 |
| Head and neck | CD86-CTLA4 | 40 | 0.0000 | 1 | 2 | 26 | 39 | 3 |
| Head and neck | APP-CD74 | 40 | 0.8305 | 204 | 181 | 57 | 0 | 1 |
| Head and neck | HLA-B-CD3D | 40 | 0.3919 | 90 | 85 | 1 | 1 | 39 |
| Colorectal | CD86-CTLA4 | 61 | 0.0147 | 1 | 1 | 18 | 40 | 4 |
| Colorectal | APP-CD74 | 58 | 0.8449 | 222 | 159 | 48 | 0 | 0 |
| Colorectal | HLA-B-CD3D | 61 | 0.3662 | 77 | 80 | 1 | 0 | 61 |
| Colorectal, 4 studies | CD86-CTLA4 | 103 | 0.0060 | 2 | 2 | 18 | 76 | 11 |
| Ovarian discovery | CD24-SIGLEC10 | 29 | 0.0067 | 3 | 2 | 81 | 26 | 0 |
| Ovarian discovery | ADAM10-CD44 | 30 | 0.4801 | 294 | 276 | 104 | 0 | 1 |
| Ovarian validation | CD24-SIGLEC10 | 14 | 0.0291 | 5 | 4 | 113 | 12 | 0 |
| Ovarian validation | ADAM10-CD44 | 16 | 0.4247 | 294 | 287 | 74 | 0 | 0 |
| Pancreas, 4 studies | CXCL12-CXCR4 | 50 | 0.0367 | 3 | 4 | 33 | 26 | 6 |
| Pancreas, by region | CXCL12-CXCR4 | 55 | 0.0628 | 5 | 5 | 22 | 24 | 14 |

At a 50 per cent detection floor, the filter comparable in absolute patient numbers to the 10 per cent floor of the larger panels, the ovarian panels hold 343 and 437 eligible routes and CD24-SIGLEC10 stands second and third by placement, first and third by the aggregate score, and 76th and 101st by the communication probability. These are the positions quoted in Section 3.13.

**Communication probabilities of exactly zero.** The LIANA+ implementation returns a probability of zero for a route that passes the 10 per cent detection rule when the upper quartile of either partner is zero, which follows from the trimean its aggregation uses. Among the routes above this occurs for 5 of 34 lung, 2 of 40 head and neck, 8 of 61 colorectal and 11 of 103 four-study colorectal CD86-CTLA4 observations, for 10 of 30, 21 of 40 and 27 of 58 APP-CD74 observations, for 3 of 29 and 3 of 14 ovarian CD24-SIGLEC10 observations and for 8 of 50 four-study pancreatic CXCL12-CXCR4 observations. A cohort position by mean probability therefore summarises a set of patient values that includes zeros.

**Colorectal cell labels, sensitivity.** The analysis of that cohort assigns granulocytes outside the myeloid compartment, group 3 innate lymphoid cells to the natural killer compartment, and mature natural killer T cells to the T compartment. A wider definition that places 2,039 granulocytes with the myeloid cells, moves 2,736 mature natural killer T cells to the natural killer compartment and drops the 361 innate lymphoid cells gives 229 eligible routes, leaves CD86-CTLA4 first by placement with a median of 0.0215, and puts 37 patients rather than 40 in the most distinctive 5 per cent; all 37 are among the 40. Both label schemes place all 2,542 plasmacytoid dendritic cells in the myeloid compartment. Rows for both are in Supplementary Data Sheet 6, under the panel names `Colorectal` and `Colorectal (wider mapping)`.

**Pancreatic shortlist overlap.** Over 2,000 resampled pairs of regions from the same patient, the mean overlap between the two shortlists of the ten highest-placed pairs is 81.5 per cent for placement and 95.9 per cent for the communication probability. This is a mean overlap between shortlists, not a proportion of draws in which a shortlist was retained whole. At a shortlist of one the probability is also ahead. Only 3 of the 55 regions detecting CXCL12-CXCR4 carry five or more close expression references for it, so its placement in that panel is not accompanied by matched support.

**Tie decomposition behind Table 7 (exploratory).** Within each study, every pair of the routes that study shares with the rest of its panel was examined. The aggregate specificity score gives both routes of a pair the same cohort value when both sit at the same median, which leaves the pair with no order. The columns below count those pairs, the ones within-patient placement then separates, and the ones placement ties that the aggregate score had already separated. Ties fall in all 28 studies and rise in none. These are comparisons between routes and not independent observations, and separating a tied pair settles which of the two routes the scale puts first, not which of them merits further work.

| Panel | Comparisons | Tied | Separated | Still tied | Newly tied | Ties after |
| --- | ---: | ---: | ---: | ---: | ---: | ---: |
| Lung | 16,200 | 1,222 | 919 | 303 | 8 | 311 |
| Breast | 46,500 | 2,305 | 1,994 | 311 | 135 | 446 |
| Head and neck | 30,525 | 1,718 | 1,414 | 304 | 67 | 371 |
| Ovarian | 131,584 | 14,766 | 10,426 | 4,340 | 88 | 4,428 |
| Colorectal | 77,224 | 7,210 | 6,770 | 440 | 82 | 522 |
| Pancreatic | 122,512 | 16,861 | 15,494 | 1,367 | 176 | 1,543 |
| **All six** | **424,545** | **44,082** | **37,017** | **7,065** | **556** | **7,621** |

Placement therefore separates 84.0 per cent of the pairs the aggregate score leaves tied and ties 0.15 per cent of the 380,463 pairs that score had separated. The reduction in ties within a panel runs from 70 per cent in ovarian to 93 per cent in colorectal carcinoma.

**Direction on the orderable subset.** Over the routes the aggregate score orders, placement has the smaller between-study range in five of the six panels, by 0.0019 in lung, 0.0028 in breast, 0.0120 in head and neck, 0.0067 in ovarian and 0.0180 in pancreatic carcinoma, with the colorectal pair differing by 0.000055 in the other direction, 0.141288 for placement against 0.141233 for the aggregate score. Six panels are reported as counts rather than as a test; the panels differ in the number of studies, in the sender and receiver compartments and in the size of the shared set, so they are not interchangeable units.

**Prespecified resampling intervals for the two sealed panels.** Patients were resampled within each study 2,000 times and eligibility, the ranks and the shared set recomputed on every draw; no draw was invalid. A positive difference means the aggregate score had the smaller mean range on that draw and a negative difference means placement did. The intervals describe all shared routes and remain conditional on the studies observed.

| Panel | Placement minus aggregate | Placement minus probability | Draws |
| --- | --- | --- | ---: |
| Colorectal | +0.0265 (+0.0084 to +0.0316) | -0.0874 (-0.1131 to -0.0546) | 2,000 |
| Pancreatic | +0.0290 (+0.0152 to +0.0459) | -0.0272 (-0.0297 to +0.0336) | 2,000 |

**Supplementary Table 13. Planned sensitivity analyses of the two sealed panels.** Each row repeats the whole comparison under one planned variation. Pat. and Std. are the patients and studies entering it, Routes the shared set, and the last two columns the orderable subset. `added studies` drops the material examined in an earlier panel of this paper, `minimum 25` raises the cell-count floor to 25 sender and 25 receiver cells, `broader CRC` admits the 118 eligible colorectal patients rather than the 105 with a colon-specific subtype, `untreated` keeps the 36 untreated pancreatic patients, `omit Steele 11` drops one specimen, `prior region rule` applies the region rule of set 10, and `detection 25` raises the detection floor from 10 to 25 per cent.

| Panel and analysis | Pat. | Std. | Routes | Plc. | Aggr. | Prob. | Plc. ord. | Aggr. ord. |
| --- | ---: | ---: | ---: | ---: | ---: | ---: | ---: | ---: |
| Colorectal, primary | 105 | 4 | 197 | 0.158 | 0.132 | 0.245 | 0.1413 | 0.1412 |
| Colorectal, added studies | 49 | 3 | 200 | 0.140 | 0.114 | 0.193 | 0.1214 | 0.1181 |
| Colorectal, minimum 25 | 92 | 4 | 191 | 0.154 | 0.126 | 0.254 | 0.1384 | 0.1395 |
| Colorectal, broader CRC | 118 | 4 | 197 | 0.155 | 0.129 | 0.244 | 0.1450 | 0.1412 |
| Colorectal, detection 25 | 105 | 4 | 166 | 0.147 | 0.136 | 0.257 | 0.1479 | 0.1524 |
| Pancreatic, primary | 52 | 4 | 248 | 0.189 | 0.160 | 0.216 | 0.1533 | 0.1713 |
| Pancreatic, added studies | 35 | 3 | 258 | 0.165 | 0.144 | 0.199 | 0.1372 | 0.1515 |
| Pancreatic, minimum 25 | 48 | 4 | 247 | 0.182 | 0.153 | 0.197 | 0.1447 | 0.1567 |
| Pancreatic, untreated | 36 | 4 | 234 | 0.199 | 0.172 | 0.212 | 0.1612 | 0.1722 |
| Pancreatic, omit Steele 11 | 51 | 4 | 248 | 0.188 | 0.163 | 0.216 | 0.1569 | 0.1746 |
| Pancreatic, prior region rule | 52 | 4 | 248 | 0.189 | 0.160 | 0.216 | 0.1534 | 0.1716 |
| Pancreatic, detection 25 | 52 | 4 | 228 | 0.182 | 0.162 | 0.209 | 0.1664 | 0.1870 |

Over all shared routes the three estimates keep the same order in every one of these twelve analyses, the probability largest and the aggregate score smallest. On the orderable subset placement has the smaller range in all seven pancreatic analyses and in two of the five colorectal ones, the colorectal primary differing by 0.000055.

**Supplementary Table 10. Patients contributed by each study to the four-study panels.** Patients examined in an earlier panel of this paper are marked. The colorectal panel draws on the integrated colorectal atlas and the pancreatic panel on the atlas hosted at the UCSC Cell Browser; accessions are in Data availability.

| Panel | Study | Patients | Earlier panel |
| --- | --- | ---: | --- |
| Colorectal | Pelka | 56 | yes, 56 of the 61 donors of set 8 |
| Colorectal | Lee | 20 | no |
| Colorectal | Joanito | 19 | no |
| Colorectal | Uhlitz | 10 | no |
| Pancreatic | Cui Zhou | 17 | yes, the 17 patients of set 10 |
| Pancreatic | Werba | 16 | no |
| Pancreatic | Steele | 13 | no |
| Pancreatic | Chen | 6 | no |

Five of the 61 colorectal donors of set 8 were set aside before scoring: two whose material was enrichment-only, one with four regulatory T cells in the unenriched fraction and two without a colon-specific subtype. The pancreatic panel pools regions into patients before scoring, so one further confirmed tumor region joins an existing patient and the region-level analysis of set 10 is reported separately under its own unit. Of the 157 patients in the two panels, 84 come from the six studies that appear nowhere else in this paper.
